# Probing the RNA structural landscape of astrovirus VA1: the stem-loop II motif (s2m) is essential for the viral lifecycle

**DOI:** 10.64898/2026.11.30.768962

**Authors:** Macee C Owen, Lin-Chen Huang, Valeria Lulla, Astha Joshi, Ashley Hahn, David Wang, Adrianus CM Boon, Andrew B Janowski

**Affiliations:** Department of Medicine, Division of Cardiology, Washington University School of Medicine, St. Louis, Missouri, USA; Department of Medicine, Division of Infectious Diseases, Washington University School of Medicine, St. Louis, Missouri, USA; Department of Pathology, Division of Virology, University of Cambridge, Cambridge, UK; Sir William Dunn School of Pathology, University of Oxford, Oxford, UK; Department of Pediatrics, Division of Pediatric Infectious Diseases, Washington University School of Medicine, St. Louis, Missouri, USA; Department of Pathology and Immunology, Washington University School of Medicine, St. Louis, Missouri, USA; Department of Molecular Microbiology, Washington University School of Medicine, St. Louis, Missouri, USA

## Abstract

Astroviruses are RNA viruses that cause gastroenteritis and meningoencephalitis in vertebrates. Viral RNA structures serve a multifaceted role in viral lifecycles but their function in astroviruses is understudied. We characterized the RNA structural landscape of *Mamastrovirus virginiaense* (astrovirus VA1/HMO-C, VA1) by genome-wide selective 2′-hydroxyl acylation analyzed by primer extension and mutational profiling (SHAPE-MaP). We identified 67 RNA structural motifs, including six that were conserved within the VA-clade of astroviruses, and two that were conserved across the family *Astroviridae*. The stem-loop II motif (s2m) had the highest conservation score, and we tested the effect of nucleotide deletions or substitutions on this RNA element. Infectious recombinant virus could not be recovered upon partial deletion of the s2m or substitutions of guanine-cytosine (G-C) base pairs predicted to perturb the secondary structure. Compensatory substitutions that restored the G-C base-pairs and the s2m structure, enabled recovery of infectious viruses, demonstrating the s2m to be essential for VA1. We also tested the function of the *Mamastrovirus hominis* (human astrovirus 1) s2m, and the s2m was important but not essential for the viral lifecycle. Our study adds to our understanding of RNA motifs in astroviruses and connects the importance of the s2m’s structure to the viral lifecycle.

## Introduction

RNA viruses are compact biological entities with many viral sequence elements having multiple functions(1). While a well-established function of the viral genome is to encode viral proteins, viral RNA also forms complex secondary and tertiary structures that have diverse roles during the viral lifecycle(2–4). The RNA structural landscape of most RNA viruses, however, is understudied as whole genome profiling for RNA structures has been conducted only on a subset of RNA viruses(4).

Astroviruses are non-enveloped, single-stranded, positive-sense RNA viruses that are approximately 6-8 thousand nucleotides in length and contain three or four open reading frames (5–7). In the International Committee on Taxonomy of Viruses (ICTV) interim report of 2024, 22 astrovirus species were recognized to infect humans, other mammals (mamastroviruses), and birds (avastroviruses)(8). Astroviruses primarily infect the gastrointestinal tract but new tropisms to the central nervous system and other tissues have been identified(6, 9). *Mamastrovirus virginiaense* (astrovirus VA1/HMO-C, VA1) is the most frequently detected astrovirus species in cases of human encephalitis(6), and it has infected most humans by adulthood(10, 11). VA1 is part of an understudied subclade of astroviruses that have been detected in human specimens over the past two decades, and include VA2/HMO-A, VA3/HMO-B, VA4, VA5/BF34, and VA6(5, 6, 12–14). The VA1-VA6 genomes share 63-72% pairwise nucleotide similarity, and to date, two separate viral species within the VA subclade have been recognized by ICTV (*Mamastrovirus homustovis*; formerly VA2/HMO-A/mamastrovirus 8; and *Mamastrovirus virginiaense,* formerly VA1/mamastrovirus 9).

While the general steps of the astrovirus lifecycle have been described, there are limited insights into the mechanisms behind these steps. In addition, it is poorly understood how viral RNA structures contribute to the viral lifecycle. After entry and uncoating, the incoming astrovirus genome is used as a template for translation of the RNA-dependent RNA polymerase (RdRP)(5). The RdRP produces additional copies of the viral genome in both the negative- and positive-sense orientations(5, 15). In addition, the RdRP synthesizes a subgenomic RNA strand, encompassing a 5′ untranslated region (UTR), open reading frame 2 (ORF2), ORFX (if present), and the 3′ UTR, which is used as a template for translation of the viral capsid and accessory X protein (XP, a viroporin) (5, 15, 16). Critical for the translation of the RdRP is the ribosomal frameshifting element (RFE) that contains a heptamer frameshift signal (RFE-HFS) and stem-loop structure (RFE-SL) (17–19). The RFE is hypothesized to be necessary for all astroviruses(17–19).

In 1993, Monroe *et al* were the first to characterize the subgenomic RNA strand for classic human astroviruses and identified three RNA structures near the 3′ end of the strand, naming them stem-loop I, II, and III motifs(20). It was later determined that the stem-loop II motif (s2m) was not exclusive to astroviruses as s2m-like structures have been identified in four additional RNA viral families, including *Caliciviridae, Coronaviridae, Picornaviridae,* and *Reoviridae*(21–24). Most astroviruses contain an s2m located near the end of ORF2, frequently with the ORF2 stop codon occurring in the top pentaloop sequence(25). The s2m sequence ranges in length from 39-43 nucleotides, and its predicted structure is highly conserved(24). In addition, the crystal structure of the severe acute respiratory syndrome coronavirus 1 (SARS-CoV-1) s2m revealed a stable conformation with distinct tertiary interactions(26). The conservation of the s2m across several divergent viral families suggests it promotes viral fitness by an undefined mechanism; however, its importance to the astrovirus lifecycle has not been experimentally evaluated(24). Interestingly, the s2m has been shown to have divergent roles in the viral lifecycle of different coronaviruses. In infectious bronchitis virus (IBV), mutation of the s2m resulted in an approximate 10-fold reduction of viral titer in *in vitro* or *ex vivo* models of infection, while in SARS-CoV-2, which has a unique uracil genetic variant, the s2m was completely dispensable(27, 28).

Given the relevance of VA1 to human health, we sought to identify and characterize the RNA structures in the VA1 genome by selective 2′-hydroxyl acylation analyzed by primer extension and mutational profiling (SHAPE-MaP). We identified structural motifs predicted to be conserved among VA1 genotypes, related VA-clade astroviruses, and across the astrovirus family. The s2m had the highest conservation score across other astrovirus genomes; therefore, we selected the s2m for further testing in a novel reverse genetics system for VA1. Upon deletion or mutation of nucleotide positions that disrupt the s2m’s secondary structure, infectious virus could not be recovered, demonstrating that the s2m is essential for the VA1 lifecycle.

## Materials and Methods

### SHAPE-MaP

For selective 2′-hydroxyl acylation analyzed by primer extension and mutational profiling (SHAPE-MaP), Caco-2 cells were grown to confluency, inoculated with VA1 at a multiplicity of infection (MOI) of 3 and incubated for 6 days (isolate C-P7; NCBI GenBank KY933670.1 with the additional A5470U genetic variant))(29). The cell culture supernatant was treated with RNase A and RNase III to remove free RNA and centrifuged for 20 minutes at 3000 x *g* and 4°C to remove debris. The virus was precipitated by overnight incubation with PEG-6000 at 4°C, followed by centrifugation for 1 h at 1600 x *g* at 4°C(30). The pellet containing the virus was resuspended in a folding buffer (0.05 M HEPES, pH 8, 0.1 M NaCl, 0.0001 M EDTA) and divided into three reactions (modified sample, control sample, and denatured sample). For modified sample, 2-methylnicotinic acid imidazolide (NAI) from 1M stock (in DMSO) was added at a final concentration of 100 mM. For the control sample, the corresponding amount of DMSO was added. Samples were then incubated at 37° C for 15 min, followed by quenching of NAI through the addition of DTT at a final concentration of 0.5 M. TRK lysis buffer was added to the above reactions to lyse the virus. Total viral RNA was extracted using Zymo RNA Clean and Concentrator-5 Kit (Zymo Research For the denatured control sample, viral RNA was first extracted without any reagent addition or modification as the former two groups, then the RNA was further incubated at 95°C for one minute and then treated with 100 mM NAI for one minute at 95°C, followed by quenching with DTT as described for the modified sample. The denatured and NAI-modified RNA was then purified again using Zymo RNA Clean and Concentrator-5 Kit (Zymo Research). Sequencing library preparation was performed according to the amplicon workflow as described previously(30). Briefly, reverse primers were designed to tile across the whole VA1 genome, resulting in amplicons of approximately 200-300 base pairs (bp) in length (**Supplemental Table 3**) These primers were divided into two groups (odds and evens, in location order). Viral RNA was reverse-transcribed using SuperScript II (Invitrogen) in separate reactions with the two groups of tiling reverse primers in MaP buffer (50 mM Tris-HCl (pH 8.0), 75 mM KCl, 6 mM MnCl_2_, 10 mM DTT and 0.5 mM deoxynucleoside triphosphate). The resultant RNA-cDNA hybrid products from two reactions were treated with RNase H and subsequently purified using the QIAquick qPCR Purification Kit (QIAGEN). These purified products were then pooled to generate double-stranded DNA using NEBNext Ultra II Non-Directional RNA Second Strand Synthesis Module (New England Biolabs). Sequencing libraries were then prepared with the Nextera XT DNA Library Preparation Kit (Illumina). Finally, the PCR amplification products were size-selected using Agencourt AMPure XP Beads (Beckman Coulter). Libraries were quantified using a Qubit dsDNA HS Assay Kit (ThermoFisher) to determine the concentration and quality was assessed with the Agilent High Sensitivity DNA kit (Agilent Technologies) on a Bioanalyzer 2100 System (Agilent Technologies) to determine average library member size and accurate concentration. The libraries were sequenced (2 × 150 bp) on a MiniSeq System (Illumina). Sequencing reads were aligned with the reference VA1 sequence (29), and SHAPE-MaP reactivity profiles for each position were calculated using ‘Shapemapper-2.15’ with default parameters(31). All SHAPE-MaP reactivities were normalized to an approximate 0–2 scale by dividing the SHAPE-MaP reactivity values by the mean reactivity of the 10% most highly reactive nucleotides after excluding outliers (defined as nucleotides with reactivity values that are >1.5 the interquartile range). High SHAPE-MaP reactivities above 0.7 indicate more flexible (that is, single-stranded) regions of RNA, and low SHAPE-MaP reactivities below 0.3 indicate more structurally constrained (that is, base-paired) regions of RNA.

### Experimentally informed secondary structure modeling of the VA1 structurome

To computationally predict the RNA secondary structure of the VA1 genome, SHAPE-MaP reactivity profiles obtained through Shapemapper were used as constraints to predict the secondary structure using Fold in RNAstructure software suite (v5.8.1) with default settings and md (maximum pairing distance) option ranged from 150-6586(32). Different maximum pairing distance commands were provided to Fold to profile the structures of the VA1 whole genome. For each maximum pairing distance window, we selected the overall genome that resulted in the lowest MFE for further analysis. The outputs of all md distance were aligned using BioEdit, and conserved structures shared across 8 out of the 9 conditions were identified(33). These structures were analyzed by RNAfold and drawn using RNAcanvas(34, 35).

### Conservation of structures across VA1, VA-clade, and other astroviruses

To assess for structural conservation across other available VA1 genomes, additional sequences containing more than 50% of the VA1 genome were downloaded from NCBI (accession numbers: OP594725.1 [misannotated in NCBI as MLB2], KM358468.1, MT432184.1, KJ920197.1, KJ920196.1, KM401565.1, GQ891990.1, MH933754.1, GQ267696.1, HM484374.1). These sequences were used to generate a multiple-sequence alignment to our reference VA1 genome using CLUSTALW(36). Each of the 67 RNA structures that we identified were tested for structural conservation by calculating a modified version (mSCI) of the structural conservation index (SCI)(37). We define the mSCI as the calculated consensus MFE of the structure constrained to the identified VA1 structure using the RNAalifold webserver (http://rna.tbi.univie.ac.at/cgi-bin/RNAWebSuite/RNAalifold.cgi) with default settings except for no dangling end energies(38), divided by the MFE of the VA1 RNA structure as calculated by RNAfold. For comparisons across VA1 genomes, we did not include the covariance value of the consensus sequence because of low predictive value of covariance in highly similar sequences(39). For each structure, the adjusted minimum free energy (AMFE) was calculated in order to normalize structural thermodynamic stability to length: AMFE = 100 × MFE of the structure divided by the sequence length. If the AMFE of a structure was >0, we normalized those values to 0.

For analysis of other VA clade and other reference astroviruses, we created multiple sequence alignments using LocARNA using default settings(40) with NCBI and ICTV reference sequences from the 2024 interim report for Astroviridae (**Supplemental Table 4**). For the mSCI for VA-clade and all astrovirus analyses, we included the covariance score to calculate the mSCI. Alignments were also used in RNAz v2.1 to calculate an RNA-class probability score, using default settings(41). Sequence regions of interest had RNA structures predicted by RNAfold and drawn using RNAcanvas. For generation of an astrovirus phylogenetic tree, the ORF2 sequence from the above astrovirus genomes were aligned by CLUSTALW using default settings. The alignments were trimmed using trimAI to remove regions of uninformative sequences(42). The best fit model was selected using MEGA12 and a maximum likelihood tree was generated using the LG model with discrete gamma distribution and 100 bootstraps (36).

For alignment of s2m sequences, representative astrovirus genomes containing the s2m were included. In addition, we included genomes of coronaviruses that the s2m has been studied: SARS-CoV-1 (NC_004718.3), SARS-CoV-2 (NC_045512.2), and Infectious bronchitis virus (NC_001451.1). We also include a representative species from *Picornaviridae* (Equine rhinitis B virus NC_003983.1), *Caliciviridae* (Dog Norovirus FJ692500.1), and *Reoviridae* (Hubei tetragnatha maxillosa virus 9, protein/segment 4 KX884602.1). Sequences were aligned by LocaRNA.

### Astrovirus VA1 reverse genetics system

Previously, no reverse genetics system existed for VA1, while other systems existed for other human-infecting astroviruses(16, 43). The reference VA1 genome (NC_013060.1) was synthesized using gBlocks (Integrated DNA Technologies)(44). This genome contains 4 or 5 nucleotide substitutions relative to previously propagated VA1 stocks, allowing for differentiation of recombinant virus(29, 45). Bacterial toxicity hindered full assembly of the genome into a single plasmid. The toxicity localized to ORF1a, so the genome was split into two plasmids (**Supplemental Fig. 3A**). Plasmid p1629 contains a BamHI restriction site, T7 promoter (TAATACGACTCACTATAG) followed by the first 1629 nucleotides of the VA1 genome in the pSMART plasmid (Lucigen). p5023 contains a BamHI and BlpI restriction site, nucleotides 1610-6586 followed by a poly-A sequence of 18 adenosines, followed by EciI and SbfI digest sites inserted into pUC19. To introduce mutations, synthetic DNA encoding for the nucleotides 6080-6586 were commercially synthesized, a poly-A tail added by overlap PCR, and cloned into p5023 using AgeI and SbfI (**Supplemental Table 1**).

Due to low yields of p1629, the fragment was amplified by PCR using PfuUltra II Fusion HS DNA Polymerase (Agilent Technologies). PCR was conducted using the vendor’s PCR conditions except for an annealing temperature of 56°C, 32 cycles, and primers (Forward: 5′-GTTTTCCCAGTCACGACGTTG-3′; Reverse 5′-CAACGGTGCCATCCTCAATC-3′) were used.

PCR products were confirmed by gel electrophoresis and extracted using a PCR clean-up kit (Qiagen). Wild-type and mutant p5023 plasmids were linearized using BamHI and BlpI. NebBuilder HiFi assembly (New England Biolabs; NEB) was used to combine the two fragments using a mass ratio of 1:2.5 (p1629 PCR product to p5023) by incubating the fragments for two hours at 50°C. The DNA was column purified (Zymo Research), and linearized overnight with EciI at 37°C. The DNA was again column purified (Zymo Research). A total of 1 µg of DNA was used for *in vitro* transcription using mMESSAGE mMACHINE T7 Ultra Transcription kit (Invitrogen) with the 5′ end capped with anti-reverse cap analog and supplemented with GTP (1 µL per 20 µL total reaction). After two hours at 37°C, Turbo DNase was added for 15 minutes at 37°C. The RNA was purified using RNeasy columns (Qiagen). Two sets of *in vitro* transcribed (IVT) RNA were generated for every VA1 mutant genome.

A total of 1.5 µg/well of VA1 IVT RNA was transfected into BHK-21 cells in 12-well plates using 3 µL/well of Lipofectamine MessengerMax (Invitrogen) and following the manufacturer’s protocol. The cells were incubated for 48 hours and then freeze-thawed three times with the lysate cleared by centrifugation. A total of 300 µL of lysate was used for infection of Caco-2 cells in a 6-well format(46). After five days, the cells were freeze-thawed three times, and the cell lysate passaged three more times in Caco-2 cells. For all WT and mutant genomes, three separate experiments with three replicates each were passaged in parallel. For all genomes that were viable, the s2m region was amplified by RT-PCR and Sanger sequenced.

A previously described fluorescent focus forming assay (FFA) was used to quantify the infectious titer of VA1 in focus forming units per mL (FFU/mL)(47). Multi-step growth curves were completed using Caco-2 cells with a multiplicity of infection (MOI) of 0.01, with samples collected at 1, 24, 48, and 96 hpi. A total of three separate experiments with three replicates each were conducted. The RNA from the cell fraction was extracted and quantified by qRT-pCR using a previously published protocol(45, 46). The infectious viral titer was measured by FFA at 1, 48, and 96 hpi.

### Immunofluorescence

Immunofluorescence was conducted on BHK-21 cells transfected using full-length VA1 genomic IVT RNA from the reverse genetics system(29, 47). BHK-21 cells were grown in chambered slides (4-well Nunc Lab-Tek; ThermoFisher) coated with 0.1% gelatin and transfected using the same methods for the reverse genetics system using WT and mutant genomes, except 750 ng of VA1 IVT RNA was used with 1.5 µL/chamber of Lipofectamine MessengerMax. Cells were then washed with PBS 48 hours after transfection and then fixed with 10% paraformaldehyde for 10 minutes. The cells were then washed three times with PBS, 5 minutes each at room temperature, then permeabilized with 0.1% Triton X-100 for 20 minutes. The cells were then washed twice for five minutes each at room temperature and then blocked overnight in 10% horse serum-PBS at 4°C. The cells were then stained with Mab2a2, a mouse monoclonal antibody to the VA1 capsid at a dilution of 1:2000 in 10% horse serum-PBS and incubated for one hour at 4°C(10, 48). The cells were washed three times with PBS with 0.1% Tween-20 for five minutes each at room temperature, and secondary antibody was added at 1:500 using Alexa 488 goat anti-mouse IgG (ThermoFisher) diluted in 10% horse serum-PBS. The cells were incubated at room temperature for one hour, washed three times with PBS and 0.1% Tween-20 for minutes each at room temperature, then nuclei were stained with DAPI for five minutes at room temperature. One final wash with PBS and 0.1% Tween-20 was performed at room temperature for five minutes, and then coverslips were added with the cells visualized with a Zeiss Cell Observer inverted microscope at 20X magnification. Image editing was performed using the Zen 2.3 lite application (Carl Zeiss Microscopy).

### Human astrovirus 1 reverse genetics system

A previously published reverse genetics system for HAstV1 was used with a modified PAVIC1 plasmid(43, 49). Mutant s2m sequences were introduced using site-directed mutagenesis. The resulting plasmids were linearized with XhoI and IVT synthesized using mMESSAGE mMACHINE T7 Transcription kit (Invitrogen). The HAstV1 IVT RNA was electroporated into BSR cells as previously described(16). For virus passaging and multistep growth curves, the collected supernatant was treated with 10 µg/mL Type IX trypsin (Millipore-Sigma) for 30 min at 37°C, diluted with serum-free media, and used for infection of Caco-2 cells. After three hours, the media was replaced with serum free media containing 0.6 µg/mL trypsin and incubated for 48-72 hours. After 3 freeze-thaw cycles, viral stocks were titrated using Caco-2 cells with a MOI 0.1 in the absence of trypsin(16). Virus was detected by immunofluorescence with 0.26 µg/mL of 8E7 astrovirus antibody (Santa Cruz Biotechnology, sc-53559). Infected cells were counted by infrared detection and automated LI-COR software. For multi-step growth curves, samples were collected at 1, 6, 12, 24, 36, 48, 72, and 96 hpi, with a total of three separate experiments.

### Human astrovirus 1 replicon system

A previously published HAstV1 replicon system was utilized(16). The s2m deletion was introduced using available restriction sites. The plasmids were linearized with XhoI and IVT was produced using mMESSAGE mMACHINE T7 Transcription kit. Huh7.5.1 and HEK293T cells were transfected in triplicate with HAstV1 replicon IVT RNA using Lipofectamine 2000 (Invitrogen) following a previously described protocol(50). The transfected cells were incubated for 18 hours. Replicon activity was calculated as the ratio of Renilla (subgenomic reporter) to Firefly (co-transfected loading control RNA, cap-dependent translation) using Dual-Luciferase Stop & Glo Reporter Assay System and normalized by the same ratio for the control WT replicon. Three independent experiments, each in triplicate, were performed.

### Statistical analysis

Data was analyzed and graphed using Prism 10.6.1 (GraphPad). Parametric and non-parametric comparisons were made where appropriate. Post-hoc testing of Kruskal Wallis comparisons was completed by Dunn’s multiple test correction. For multi-step growth curves, mutants were compared to WT by logarithmically transforming the data and comparing using a two-way-ANOVA after excluding the one-hour timepoint. Post-hoc testing was conducted using Sidak’s multiple comparison or mixed-effect model with Geisser-Greenhouse analysis. Adjusted P-values ≤0.05 were considered significant.

## Results

### SHAPE-MaP identifies that the majority of the VA1 genome contributes to secondary structure formation

To investigate the RNA structural landscape of VA1, we performed SHAPE-MaP on genomic VA1 RNA in virions, using a cell passaged isolate (C-P7) purified by polyethylene glycol precipitation (**Fig. 1A**)(29). The SHAPE reactivity profile was used to identify RNA structures across the genome. Because structure identification is dependent on the number of nucleotides used for folding, we analyzed the VA1 genome under different window sizes (ranging from 150 nucleotides to the entire genome) to build a comprehensive structurome using arc-plots (**Fig. 1B** and **Supplemental Fig. 1**). The predicted RNA structures were distributed throughout the genome, including all ORFs, and the 5′ and 3′ untranslated regions (UTRs) with potential long-range interactions (**Supplemental Fig. 1**). Depending on the window size, 58-60% of the nucleotides in the VA1 genome were predicted to base-pair with another nucleotide. We identified a total of 67 predicted RNA structures that were present in at least 8 out of 9 window sizes and had a minimum free energy (MFE) of <0 kcal/mol (**Fig. 1B**, and **Table 1**). The structures ranged from 10-292 nucleotides in length and included both the RFE-SL and s2m, two structures that were expected to be identified by SHAPE-MaP.

**Figure 1:**
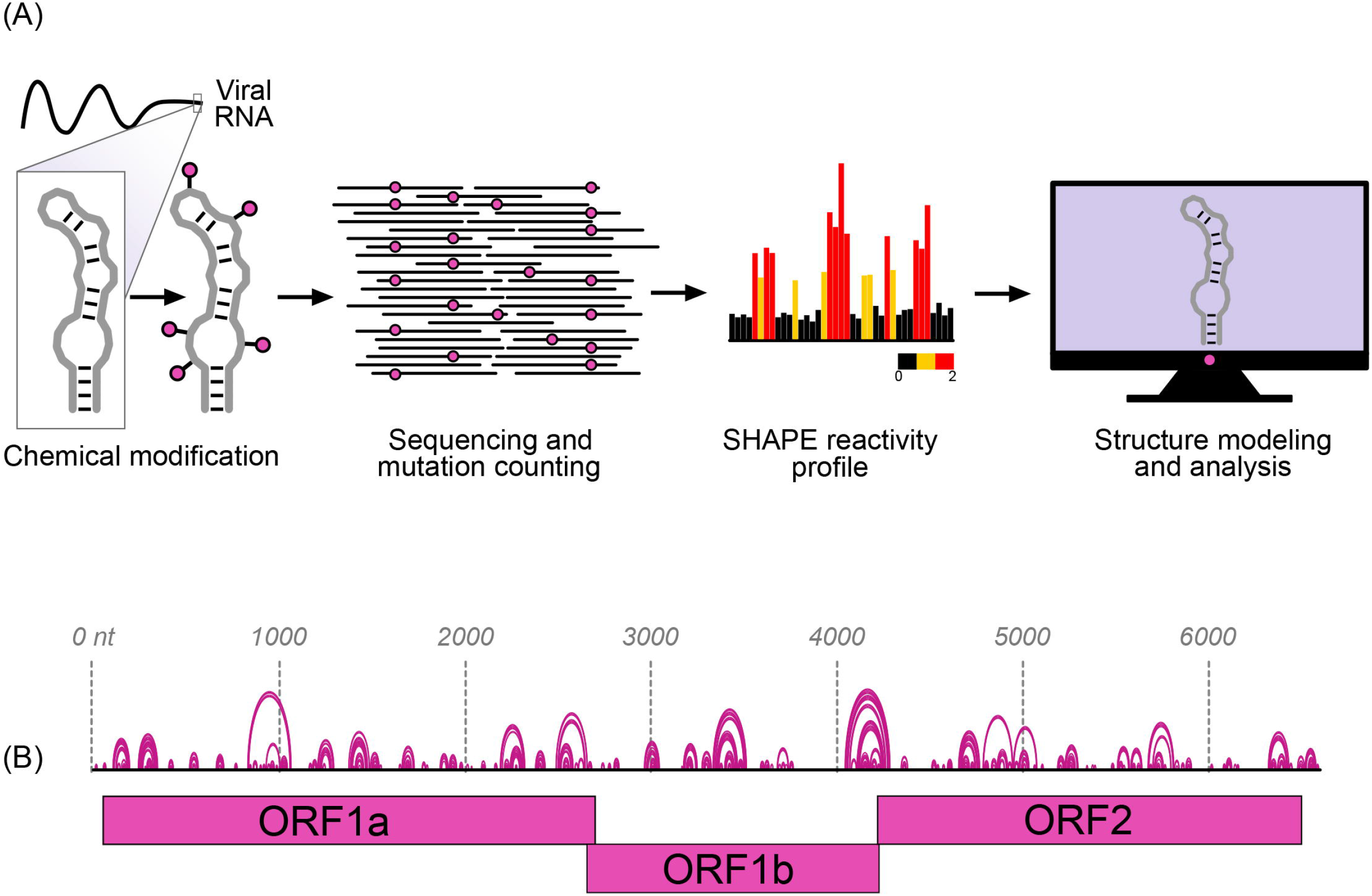
SHAPE-MaP analysis of VA1. (**A**) Flowchart of the generalized SHAPE-MaP protocol used to analyze the RNA structure of the VA1 astrovirus genome. Virions were isolated and treated with chemical probes that preferentially modify conformationally dynamic nucleotides in the RNA genome inside the virions. The RNA is then isolated and reverse transcribed with mutations occurring at nucleotides that were chemically modified. The resulting cDNA is amplified, sequenced, and mutations were identified to generate a SHAPE reactivity profile of the RNA sequence. The SHAPE reactivity data is then used to model and analyze RNA structures. (**B**) Arc diagram of the RNA structures detected in the VA1 genome that were present in at least 8 out 9 analyzed windows. A total of 67 predicted RNA secondary motifs were identified. The open reading frame (ORF) organization of the VA1 genome is also shown.

**Table 1:**
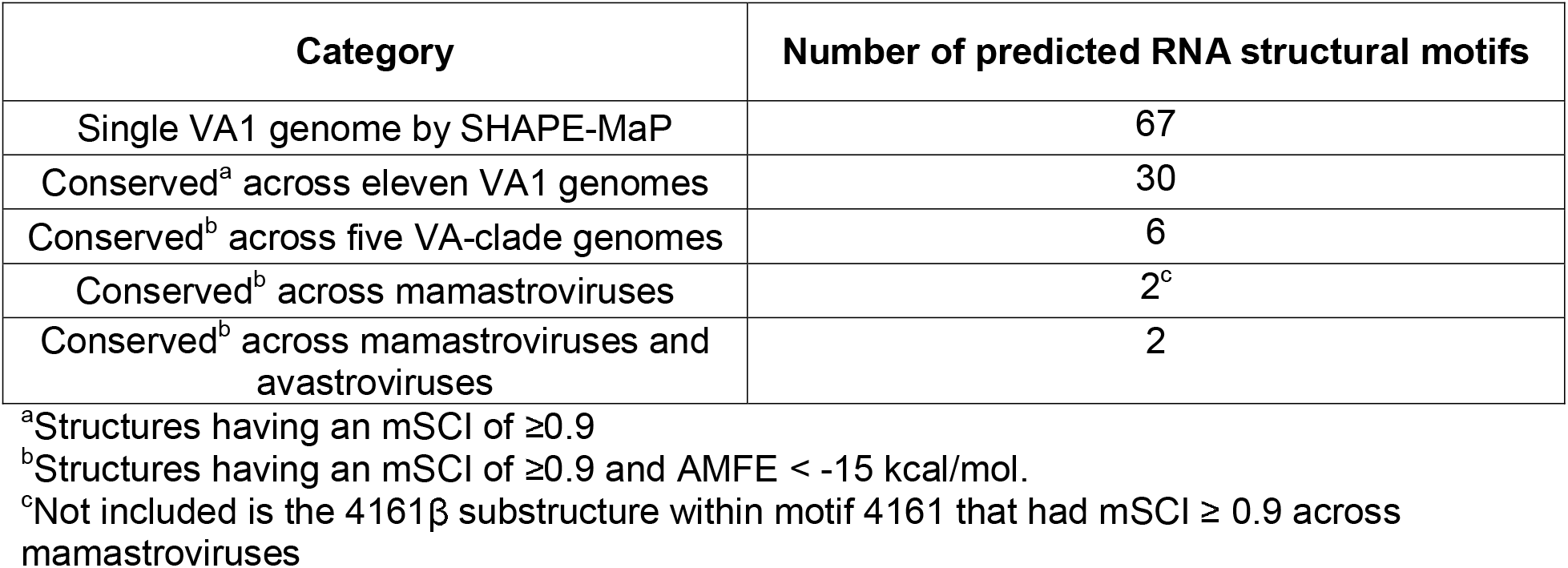
Identification of structural RNA motifs conserved across astroviruses.

### Predicted RNA structures are conserved across other VA1 genomes

To further determine the significance of these 67 structures, we assessed the conservation of these structures in 10 publicly available VA1 genomes(51). These genomes have ≥94.4% nucleotide similarity compared to the reference genome used in SHAPE-MaP and were isolated from stool, blood, or the central nervous system. To quantify structural conservation, we implemented a modified structural conservation index (mSCI) that incorporates the SHAPE-MaP data and is based on previously published index (SCI) used to identify RNA structures in viral genomes(52–55). This metric allows for quantification of the impact of genetic variation on RNA structures with scores typically ranging from zero (representing no to low structural conservation) to one or greater (reflecting high structural conservation)(56). The mSCI uses the MFE of the consensus structure generated by RNAalifold, constrained to the SHAPE-MaP predicted structure, and is divided by the MFE of the SHAPE-MaP structure. The covariance term was omitted to increase the accuracy of mSCI as reported previously when analyzing sequences with high nucleotide similarity(38, 39). Because some of the consensus structures generated by the algorithm had low thermodynamic stability, we also calculated the adjusted minimum free energy (AMFE) by using the MFE of the consensus structure, divided by the number of nucleotides in the structure, and multiplying by 100(57, 58). This metric allows us to normalize consensus structures by length and then stratify based on thermodynamic stability.

Of the 67 structures, we found that 48 had an mSCI of >0.7 with 30 having an mSCI >0.9 (**Fig. 2A**; **Table 1**). Structures with a high mSCI were identified across all open reading frames and in both the 5′ and 3′ UTRs. As expected and based on its known functional importance, the RFE-SL had high conservation with an mSCI of 1, supporting the analysis approach (**Fig. 2A**). In addition, the s2m also had an mSCI of 1 (**Fig. 2A**). Interestingly, a 244 nucleotide long predicted structure that encompassed the end of ORF1b and the start of ORF2 also had an mSCI of 1. We also noted that 9 structures had an mSCI of <0.5 and an AMFE >-5.9 kcal/mol, indicating low thermodynamic stability and low conservation across VA1 genomes. Others have reported a correlation between thermodynamic stability with evolutionary conservation and function(57, 59).

**Figure 2:**
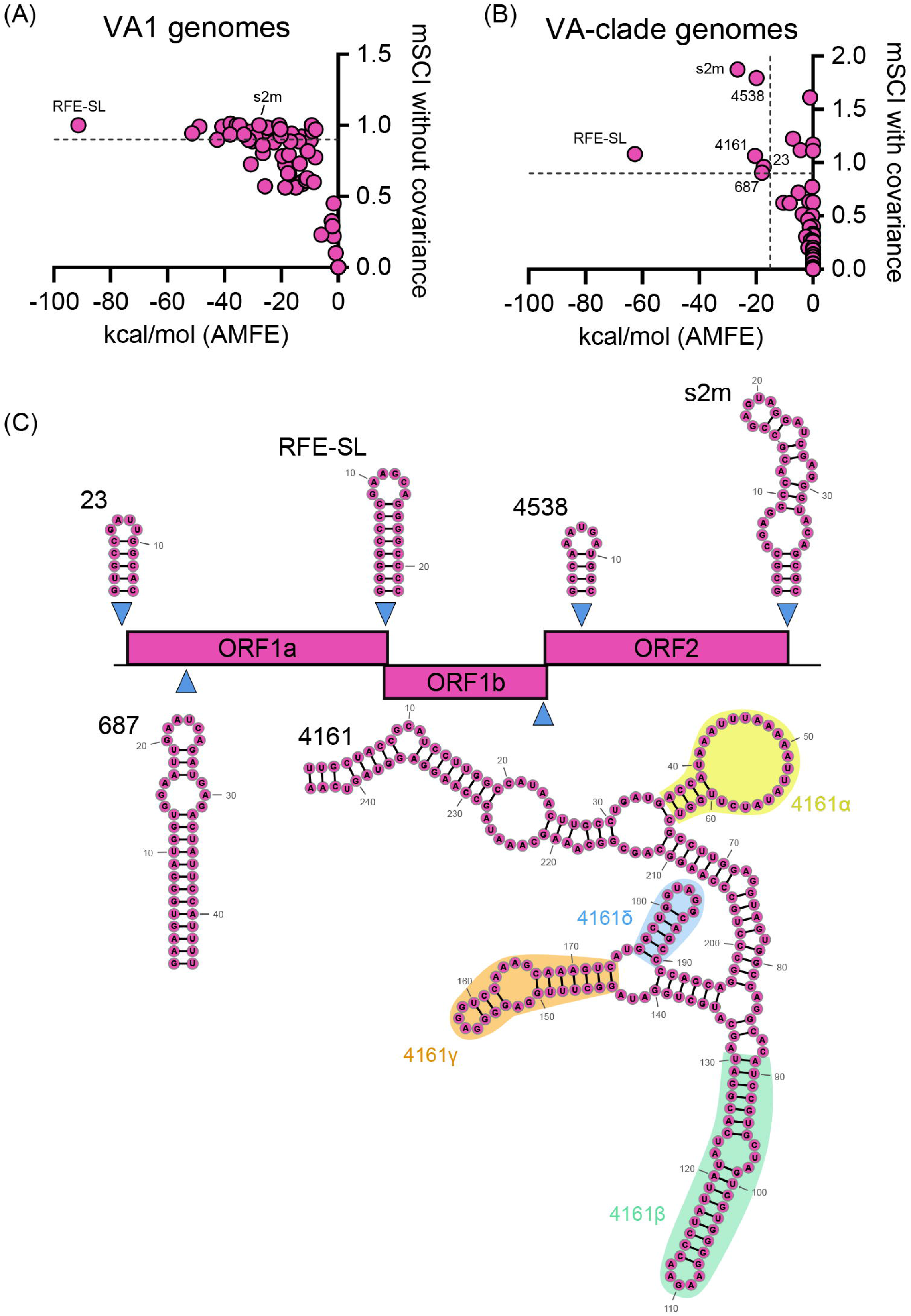
Conserved RNA structures present in VA1 and VA-clade genomes. (**A**) For each of the 67 structures identified by SHAPE-MaP, structural conservation was assessed in 10 additional publicly available VA1 genomes. The modified structural conservation index (mSCI) was calculated, which quantifies structural conservation using the consensus minimum free energy (MFE) of the consensus sequence without covariance divided by the reference VA1 RNA structure MFE. Scores near 0 reflect little to no structural conservation, while scores near 1 are consistent with structural conservation. The adjusted MFE (the minimum free energy of the consensus structure normalized to length; AMFE) were also calculated for each motif. A total of 48 structures had an mSCI ≥ 0.7, and 30 with a mSCI of ≥ 0.9. Dotted horizontal line represents an mSCI of 0.9. The ribosomal frameshifting element stem-loop (RFE-SL) and stem-loop II motif (s2m) are labeled. (**B**) Structural conservation of the 67 RNA motifs across VA-clade astroviruses (VA1-VA5/BF34). The mSCI including covariance and the AMFE were calculated for each structure. A cutoff of mSCI ≥ 0.9 and AMFE <-15 identified six structures, including the RFE-SL, the s2m, and motifs centered on nucleotides 23, 687, 4161, and 4538. Horizontal dotted line represents an mSCI of 0.9, and the vertical dotted line represents an AMFE of −15 kcal/mol. (**C**) Diagram of the VA1 genome with the location of the six VA-clade structures with an mSCI > 0.9 and AMFE < −15 kcal/mol. The 4161 motif had four substructures present, designated as 4161α (yellow), 4161β (green), 4161γ (orange), and 4161δ (blue).

### RNA structural conservation across VA-clade astroviruses

Given the identification of multiple RNA structures of interest, we next determined if the 67 structures from the VA1 genome were conserved in other astrovirus species within the VA-clade (**Supplemental Fig. 2**). We used the five NCBI RefSeq sequences for VA-clade astroviruses (VA1-VA5/BF34; VA6 was not included because the genome was incomplete), aligned the genomes by CLUSTALW, and calculated the mSCI and AMFE from each RNA structure. In contrast to the VA1 genome analysis (**Fig. 2A**), mSCI calculation included the covariance value because of the nucleotide divergence of VA-clade astroviruses(38, 39).

Among the VA-clade genomes, a total of 11 structures had an mSCI of >0.9 (**Fig. 2B**). When combined with the thermodynamic stability, we found that only 2 structures had an mSCI of >0.9 and AMFE <-23.9 kcal/mol, as this AMFE value represents the average MFE of a random 100 nucleotide structure with equimolar ratios of adenosine, cytidine, guanosine, and uridine (**Fig. 2B**) (60). The RFE-SL was again identified as a conserved structure with an mSCI of 1.08, and the s2m had the highest mSCI with a score of 1.87. If an arbitrary, less stringent AMFE threshold was set at <-15 kcal/mol (dotted line **Fig. 2B**), four additional structures with mSCI >0.9 were identified, including motifs centered at nucleotide positions (relative in the VA1 genome) 23 (5′ UTR), 687 (ORF1a), 4161 (ORF1b to ORF2), and 4538 (ORF2; **Fig. 2B** and **2C**, **Table 1**). The five remaining structures with an mSCI >0.9 had AMFE ≥-7 kcal/mol, demonstrating low thermodynamic stability of their consensus structure relative to the sequence length (**Fig. 2B**). These structures had covariance values significantly exceeding the consensus structure MFE term, which are poorly predictive of conserved RNA structures (38, 51, 61).

### Motifs with conservation across the astrovirus family

We next determined if the six motifs that had an mSCI >0.9 and AMFE <-15 kcal/mol in VA-clade astroviruses also had conservation that extended to other mammalian and avian astroviruses (**Table 1**, **Table 2**, **Supplemental Fig. 2**). We analyzed the 22 astrovirus species recognized by the 2024 ICTV interim report, by creating a multiple sequence alignment using a structure-based approach, LocARNA (40). This algorithm enhances detection of RNA structures as sequence-based alignment tools often fail when using sequences with <60% nucleotide identity(56). We calculated the mSCI using the same approach as for the VA-clade but we did not constrain the structure. To further corroborate the conservation of these motifs through a different approach, we used RNAz, which has been previously used in identification of conserved viral RNA structures(41, 52, 55, 62, 63). This algorithm predicts structural RNAs by producing an RNA-class probability score(41). Scores >0.5 are considered significant with >0.9 used as a stringent cut-off with an estimated false positive rate of ∼1%(41). Of the six structures, only the RFE-SL and the s2m had mSCI scores >0.9 (**Table 2**). RNAz also identified conservation for both with an RNA-class probability score of ≥0.9. Analysis of the individual RFE-SL sequences revealed nucleotide and structural diversity (**Fig. 3**). Generally, there was a guanine-cytosine (G-C) rich stem region that was variable in G-C composition and length (**Fig. 3B**). The loop was also variable in length, predicted to contain 4-10 nucleotides of varying nucleotide composition, with a bulge present in *A. intestini* (**Fig. 3B**). These findings suggest that formation of a stem-loop structure in the RFE is important for astroviruses, with covariation in the stem that maintains the general structure, but variability in length and nucleotide composition can occur.

**Figure 3:**
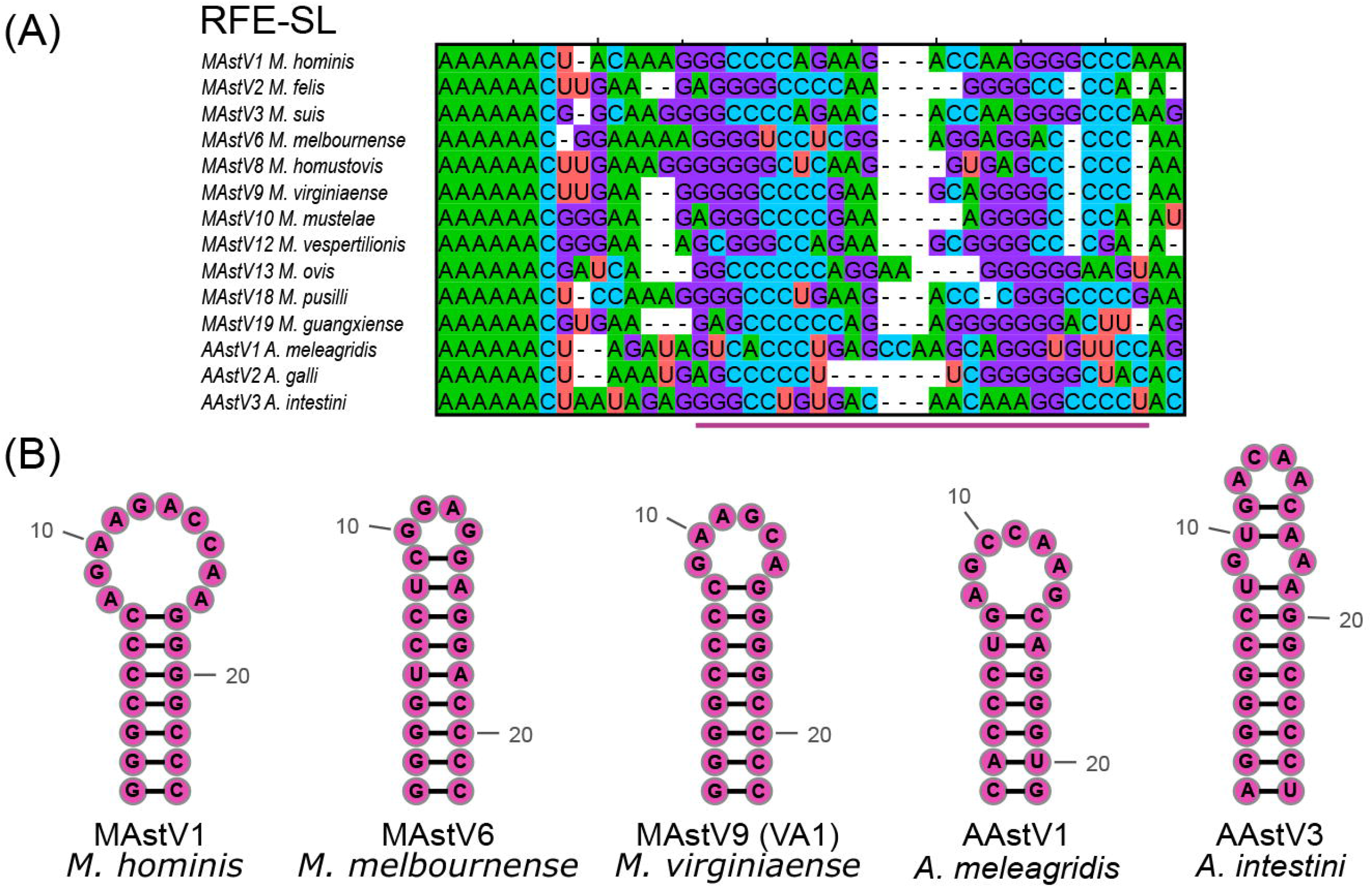
Conservation of the astrovirus ribosomal frame-shifting element stem-loop (RFE-SL) motif. (**A**) Multiple sequence alignment of the slippery-sequence heptamer followed ribosomal frameshifting element stem-loop (RFE-SL) structure. Sequences included are mammalian and avian astrovirus species recognized by ICTV that contained the region of interest. Fuchsia bar represents the relative location of the motif in the alignment. (**B**) Representative structures of the RFE-SL structure across the *Astroviridae* family. Nucleotide positions are numbered relative to each individual structure.

**Table 2:**
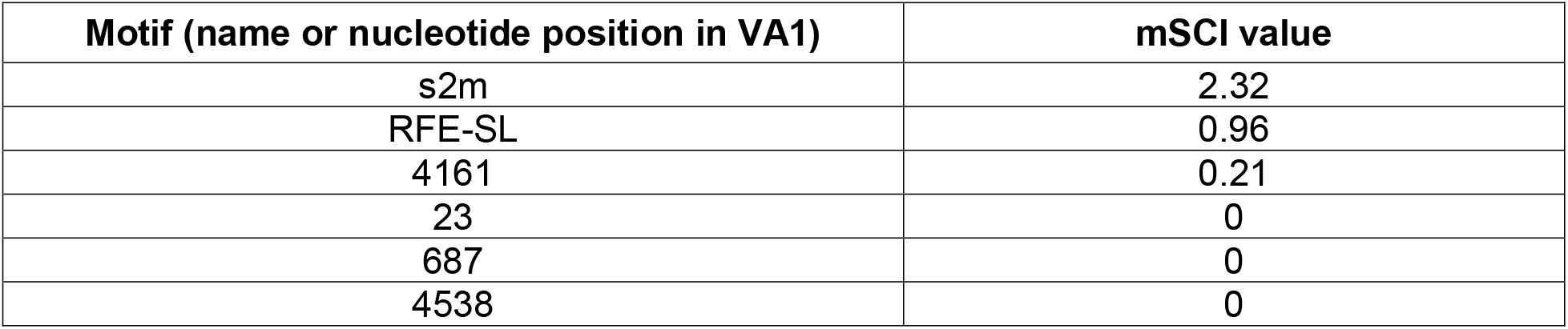
Modified structural conservation index of six RNA motifs measured across the astrovirus family. The LocARNA alignment was used for calculation of the mSCI and included both mamastrovirus and avastrovirus genomes.

| **Motif (name or nucleotide position in VA1)** | **mSCI value** |
|---|---|
| s2m | 2.32 |
| RFE-SL | 0.96 |
| 4161 | 0.21 |
| 23 | 0 |
| 687 | 0 |
| 4538 | 0 |

### The s2m is highly conserved in both nucleotide and structural composition

The s2m had the highest mSCI of the six structures conserved in VA-clade astroviruses (mSCI =1.87; **Fig. 2B**). Using BLAST, we identified s2m sequences in 16 of 22 ICTV representative astrovirus species genomes and the s2m was absent in *M. melbournense, M. tursiopis, M. hipposideri, M. pusilli, M. guangxiense, and A. intestine* (the *M. hipposideri* genome lacks a reported 3′ UTR sequence) and *M. taphozoi* has two s2m sequences as have been previously reported (**Fig. 4A**) (25). Across the 16 s2m-containing astroviruses, the s2m had an mSCI value of 2.32 (AMFE = −29.5 kcal/mol; **Table 2**), more than double the RFE-SL mSCI score, suggesting functional importance. When including all astrovirus genomes, the mSCI score decreased to 1.64. The s2m has conservation of both its nucleotide sequence and structure with covariance occurring in the stem region (nucleotide positions 1-6 covary with positions 39-44; **Fig. 4A**). One astrovirus, *M. mustelae*, had a single nucleotide insertion in the loop segment but still maintained the predicted s2m structure (position 23; **Fig. 4A**). The s2m is also present in viruses of other families including coronaviruses, picornaviruses, caliciviruses, and reoviruses (**Fig. 4A**). When including representative viruses of these viral families with the s2m sequences from astroviruses for the mSCI calculation, the score was 2.53. For SARS-CoV-1, the s2m has been crystalized and its structure matched the predicted SHAPE-MaP structure for the VA1 s2m (**Fig. 4B**)(26).

**Figure 4:**
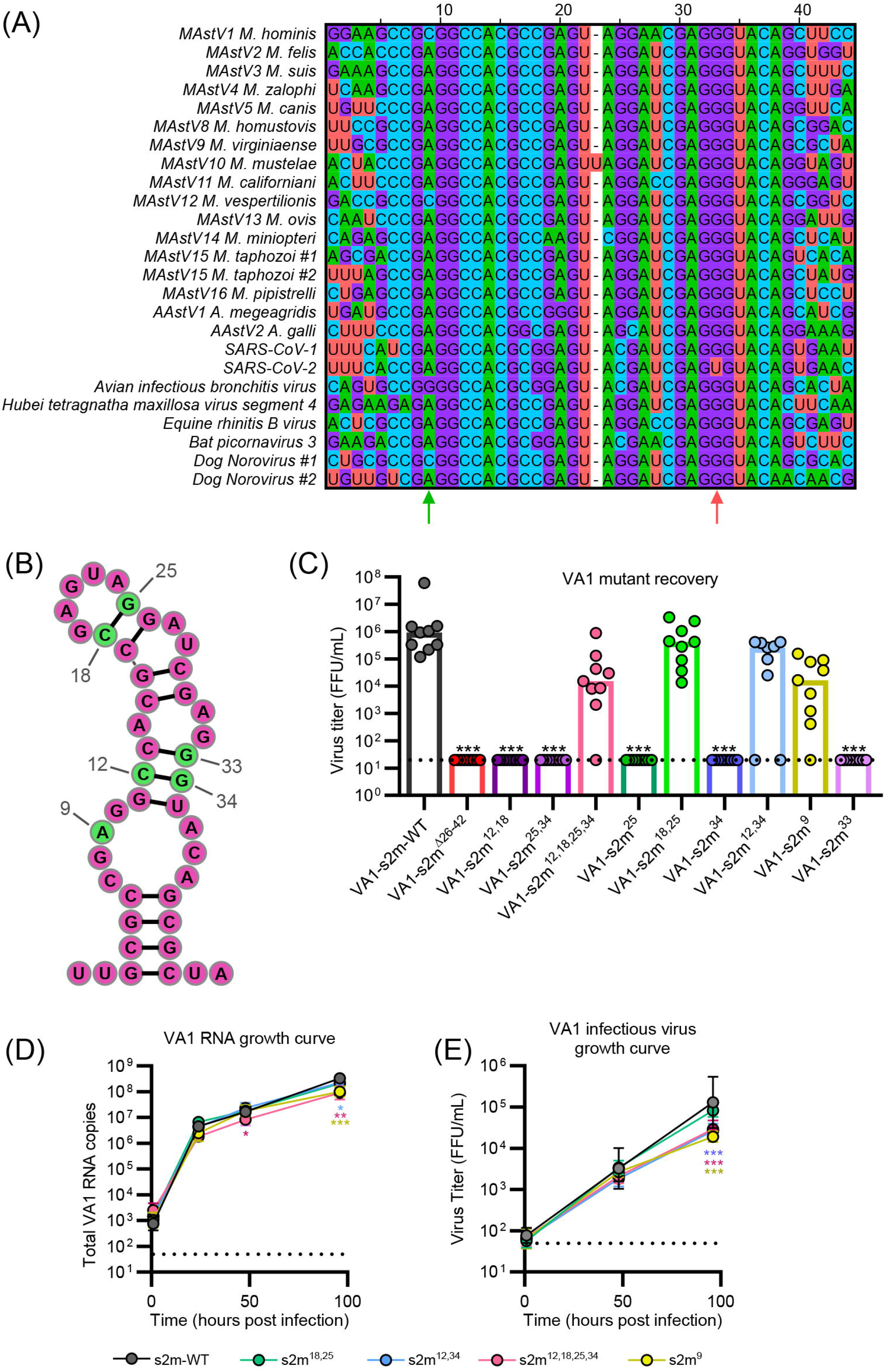
The VA1 s2m is a highly conserved RNA structure that is essential for VA1. (**A**) Multiple sequence alignment of the s2m from all s2m-containing astroviruses, and representative sequences from coronaviruses, picornaviruses, caliciviruses, and reoviruses. The green arrow denotes position 9 and red arrow denotes position 33 in the s2m alignment. The *M. taphozoi* and dog norovirus genomes contains two separate s2m sequences and both were included. (**B**) Predicted secondary structure of the VA1 s2m, nucleotides in green were selected for mutagenesis. Nucleotide position 23 of the s2m alignment is not represented in the VA1 structure since it is an insertion and exclusive to *M. mustelae*. (**C**) Wild type (WT) or mutant VA1 genomes were transfected, then serially passaged in Caco-2 cells, with the lysate quantified by focus forming assay. Disruption of the VA1 s2m secondary structure through deletion (s2m^Δ26-42^), single (s2m^25^ and s2m^34^) or double substitutions (s2m^12,18^ and s2m^25,34^) resulted in failure to recover viable VA1 virus. Compensatory substitutions predicted to restore the s2m secondary structure (s2m^18,25^, s2m^12,34^, and s2m^12,18,25,34^) yielded viable VA1 virus in most recovery attempts. s2m^33^ contains the unique uracil genetic variant encoded by the SARS-CoV-2 s2m. s2m^9^ contains a single substitution at a position that does not form a G-C binding pair. Plotted are the individual virus titers for each recovery attempt, bars are the median value, and the dashed line is the limit of detection. *** denotes P≤ 0.001, by Kruskal Wallis Testing and Dunn’s multiple comparisons test. (**D and E**) Multi-step growth curve of recombinant VA1 viruses that were recoverable using an MOI of 0.01 in Caco-2 cells. A total of three experiments with three technical replicates each were conducted. For both graphs, plotted are geometric means and bars representing the geometric standard deviation. The dashed line is the limit of detection. * denotes P≤ 0.05 ** denotes P≤ 0.01, *** denotes P≤ 0.001 by two-way ANOVA with post-hoc testing conducted by Sidak’s multiple comparison.

### VA1 s2m is essential for propagation of astrovirus VA1

Given these distinctive features of the s2m, we tested the importance of the s2m for the VA1 lifecycle. We developed a reverse genetics system using the reference genomic sequence (NC_013060.1; **Supplemental Fig. 3A**). This genome has five genetic variants compared to our previously propagated VA1 isolate (C-P7), allowing us to differentiate these genotypes(29, 45). Recombinant VA1 was consistently rescued with a median viral titer of 9.4×10^5^ focus forming units (FFU)/mL after transfection in BHK-21 cells and amplification in Caco-2 cells. The genome was sequenced and had no new consensus genetic variants relative to the reference genome. In multi-step growth curves in Caco-2 cells, viral RNA increased >1,000-fold in 24 hours with further increases over time, similar to the VA1 C-P7 genotype (**Supplemental Fig. 3B**)(29, 45).

We first determined the effect of deleting the s2m structure on the ability to rescue VA1 virus. Because the predicted stop codon for ORF2 of VA1 is located within the s2m (positions 22-25; **Fig. 4A**), the last 16 nucleotides of the s2m downstream of the stop codon were deleted (named for the nucleotide positions in the VA1 s2m: s2m^Δ26-42^; **Fig. 4B**, **Supplemental Table 1**). Compared to the wild-type (WT) virus, which was recovered in 9/9 attempts, s2m^Δ26-42^ could not be recovered in any of the 9 attempts (P≤0.001; **Fig. 4C**), suggesting that the s2m sequence or structure is critical for VA1.

Using this system, we also created substitutions of specific nucleotides of the s2m to determine the importance of sequence or secondary structure to the viral lifecycle (**Fig. 4B, Supplemental Table 1**). We first designed a double mutant that was predicted to significantly alter the secondary structure of the s2m by replacing the cytosines at positions 12 and 18 with guanines (s2m^12,18^). These substitutions affect two guanine-cytosine (G-C) base pairs that are highly conserved in the multiple sequence alignment (**Fig. 4A, Supplemental Fig. 4**). Importantly, these substitutions are synonymous and do not alter the amino acid sequence of ORF2. Attempts to rescue and grow s2m^12,18^ were not successful (P≤0.001; **Fig. 4C**). We also created a mutant genome harboring substitutions at positions 25 and 34 that form G-C base pairs with positions 12 and 18 (s2m^25,34^; **Fig. 4B**). Both guanines were converted to cytosines, which also alters the predicted secondary structure (**Supplemental Fig. 4**). The substitution at position 25 disrupts the stop codon resulting in addition of 16 amino acids to ORF2 (**Supplemental Table 2**). Like s2m^12,18^, we could not rescue s2m^25,34^ (P≤0.001; **Fig. 4C**). Next, we determined the impact of altering a single G-C base pair by creating point substitutions at position 25 alone (s2m^25^) and position 34 alone (s2m^34^). In both mutants, the guanine was converted to a cytosine, resulting in slightly altered s2m secondary structures (**Supplemental Table 1**, **Supplemental Fig. 4**). No infectious virus could be recovered from either s2m^25^ or s2m^34^ in all nine attempts (P≤0.001; **Fig. 4C**). These results demonstrate that disruption of even a single G-C base pair impacts the biological activity of the VA1 s2m.

Next, we determined if the function of the mutant s2m sequences could be restored by creating complementary substitutions that would reestablish G-C binding pairs but invert them relative to the WT s2m. Using the s2m^34^ mutant as a template, we converted position 12 from a cytosine to guanine (s2m^12,34^), which is a synonymous substitution (**Supplemental Table 1**). For s2m^25^, we altered position 18 by converting the cytosine to guanine (s2m^18,25^), also a synonymous substitution (**Supplemental Table 1**). The secondary structures for both s2m^12,34^ and s2m^18,25^ are predicted to form the WT s2m structure (**Supplemental Fig. 4)**. Both reversion mutants yielded viable virus in 7 out of 9 replicates for s2m^12,34^ and 9 out of 9 replicates for s2m^18,25^ (**Fig. 4C**). Because s2m^18,25^ was viable despite alteration of the stop codon, this finding suggests that the extension of ORF2 by 16 amino acids does not by itself compromise the viability of VA1 (**Supplemental Table 2**). Finally, we determined if we could recover a mutant in which two G-C base pair sites were inverted compared to WT. We created a quadruple mutant s2m (s2m^12,18,25,34^), that combines the substitutions of s2m^12,18^ and s2m^25,34^ that individually were unrecoverable. s2m^12,18,25,34^ is predicted to form the same secondary structure as the WT s2m and contains the substitution that disrupts the stop codon (**Supplemental Fig. 4, Supplemental Table 2**). s2m^12,18,25,34^ was recovered in 8 out of 9 replicates (**Fig. 4C**), further confirming the importance of the G-C base pairs in the s2m and that VA1 can tolerate two G-C inversions.

In the multiple sequence alignment, we noticed that position 9 of the VA1 s2m can be variable between viruses (green arrow in **Fig. 4A**), including viruses within the same family. VA1, SARS-CoV-1, and SARS-CoV-2 contain adenine at this position while *M. hominis* (classic human astrovirus 1; HAstV1) has a cytosine. This position is not predicted to form a G-C base pair (**Fig. 4B)** but has been identified to form potential long-distance tertiary interactions with an adenine (nucleotide 31 in VA1 s2m) in the SARS-CoV-1 s2m crystal structure(26). To evaluate the significance of this position and nucleotide residue, we mutated position 9 in the VA1 s2m by replacing the adenine with a cytosine (s2m^9^). The s2m^9^ mutant could be propagated in 8 of 9 replicates (**Fig. 4C**).

We were also intrigued by a unique genetic mutant identified from the SARS-CoV-2 s2m that occurs at a G-C position and is predicted to alter the s2m structure. The SARS-CoV-2 s2m contains uracil at position 33 while essentially all other s2m sequences described to date in different viruses and viral families contain a guanine at this position (red arrow in **Fig. 4A**). In the canonical s2m secondary structure, this position is predicted to form a G-C base pair, and based on our results, we hypothesized that VA1 would not tolerate this substitution, so we created s2m^33^ (**Fig. 4B, Supplemental Table 1**). Similar to the other mutations that disrupted the VA1 s2m structure, s2m^33^ was not rescued in nine attempts (P<0.001; **Fig. 4C**).

We next determined if any of the recovered VA1 mutants had a growth defect relative to WT. For all propagated mutants, we confirmed the expected s2m sequence with the engineered substitutions by deep sequencing one isolate from s2m^9^, s2m^18,25^, s2m^12,34^, s2m^12,18,25,34^. For each recombinant virus, we obtained high confidence consensus sequences that covered ≥99.7% of the genome. The expected substitutions in the s2m were identified and no other single nucleotide polymorphisms were detected. In multi-step growth curves in Caco-2 cells, there were overall statistically significant differences in total RNA quantity per well (two-way ANOVA F[4,40] =14.57, P<0.001; **Fig. 4D**) and virus titers (two-way ANOVA F[4,40] =11.4, P <0.001; **Fig. 4E**). Of the four mutants at 48 hpi, only s2m^12,18,25,34^ had lower viral RNA compared to WT (2-fold, P = 0.045), but there was no difference in the viral titer for any other mutant (all P >0.8). At 96 hpi, viral RNA and titers were reduced for s2m^12,18,25,34^ (RNA: 3.6-fold, P=0.0014; virus titer: 4.4-fold, P<0.001), s2m^12,34^ (RNA: 1.5-fold, P=0.049; virus titer: 4.9-fold P<0.001) and s2m^9^ (RNA: 3.3-fold, P<0.001; virus titer: 6.8-fold, P<0.001). s2m^18,25^ had no significant differences in RNA or viral titer (both P >0.06). These results suggest that some recombinant viruses have a modest growth defect, with s2m^9^ having the greatest reduction in viral titer at 96 hpi.

### The s2m in VA1 is essential for viral capsid protein production

To better understand the cause of the failure to rescue s2m mutant VA1 viruses, we used immunofluorescence to assess expression of viral capsid(10, 48). BHK-21 cells were transfected with *in vitro* transcribed WT or mutant genomes that maintained the s2m secondary structure and were viable in propagation (s2m^18,25^, s2m^12,34^, and s2m^12,18,25,34^). Robust VA1 capsid expression was detected in cells transfected with the WT s2m and the three genomes containing reversion mutants (**Fig. 5**). In contrast, VA1 capsid protein expression was not detected in cells transfected with genomes containing s2m mutants that were predicted to not form a stable s2m secondary structure (s2m^Δ26-42^, s2m^25^, s2m^34^, and s2m^12,18^) (**Fig. 5**). These data show that the s2m structure is required for one or more steps of the viral lifecyle prior to or including viral capsid production.

**Figure 5:**
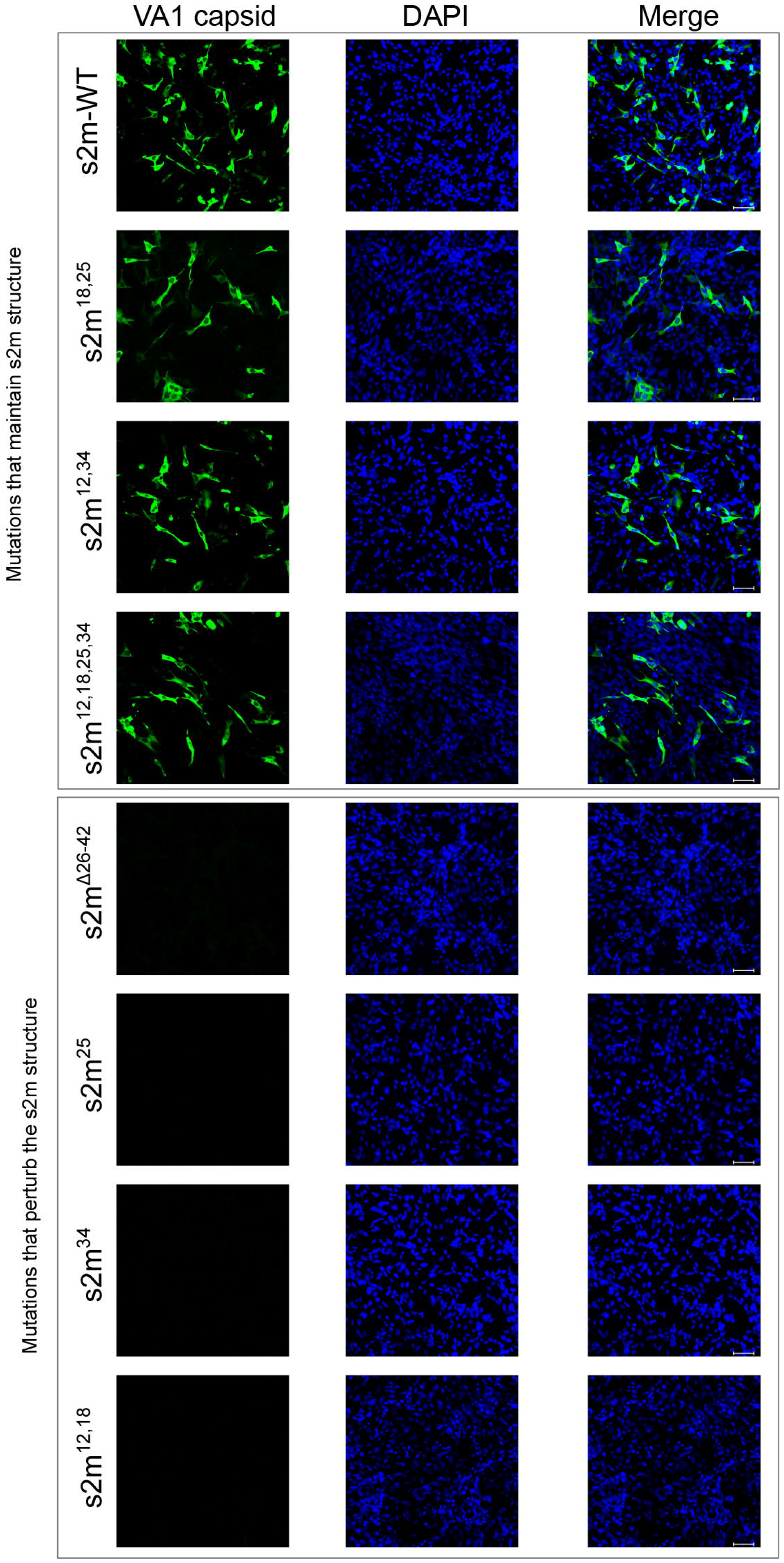
The s2m secondary structure is essential for VA1 capsid protein expression. BHK-21 cells were transfected with wild type and s2m mutant VA1 genomes and cells were stained 48 hours later for viral capsid protein expression. Capsid (green) was only detected in the cells transfected with wildtype s2m and the s2m mutant genomes that yielded viable virus *in vitro* (s2m^18,25^, s2m^12,34^, and s2m^12,18,25,34^). Capsid expression was not detected in cells transfected with VA1 genomes containing mutations that perturbed the predicted structure of the s2m (s2m^Δ26-42^, s2m^25^, s2m^34^, and s2m^12,18^) and could not be rescued *in vitro*. Nuclei stained with DAPI. Magnification was 20x, white bar represents 50 µm.

### The s2m is important but not essential for classical human astrovirus 1

Next, we evaluated the functional significance of the s2m in a different astrovirus that infects humans, HAstV1. A partial deletion of the s2m in HAstV1 was introduced using a published reverse genetics system(43). As with the VA1 s2m, the HAstV1 s2m contains a stop codon for ORF2, so we introduced a deletion of 19 nucleotides after the stop codon (HAstV1-s2m^Δ26-44^). In contrast to our results with VA1, HAstV1-s2m^Δ26-44^ could be rescued (**Fig. 6A**). We next determined if HAstV1-s2m^Δ26-44^ had a growth defect in a multicycle growth assay in Caco-2 cells. HAstV1-s2m^Δ26-44^ had reduced production of virus progeny compared to WT (two-way ANOVA F[1,4]=180, P<0.001), with 2.9- to 6-fold decreases occurring at 24 (P=0.002), 72 (P=0.009) and 96 (P=0.04) hpi (**Fig. 6B**). We further corroborated this result through a HAstV1 replicon system. In HEK293T cells, the HAstV1-s2m^Δ26-44^ replicon mutant had activity that was reduced by 80% compared to WT (P=0.001), while in Huh7.5 cells, the HAstV1-s2m^Δ26-44^ replicon activity was reduced by 40% (P=0.002; **Fig. 6C-D**). These results demonstrate the importance of the s2m for replication of HAstV1.

**Figure 6:**
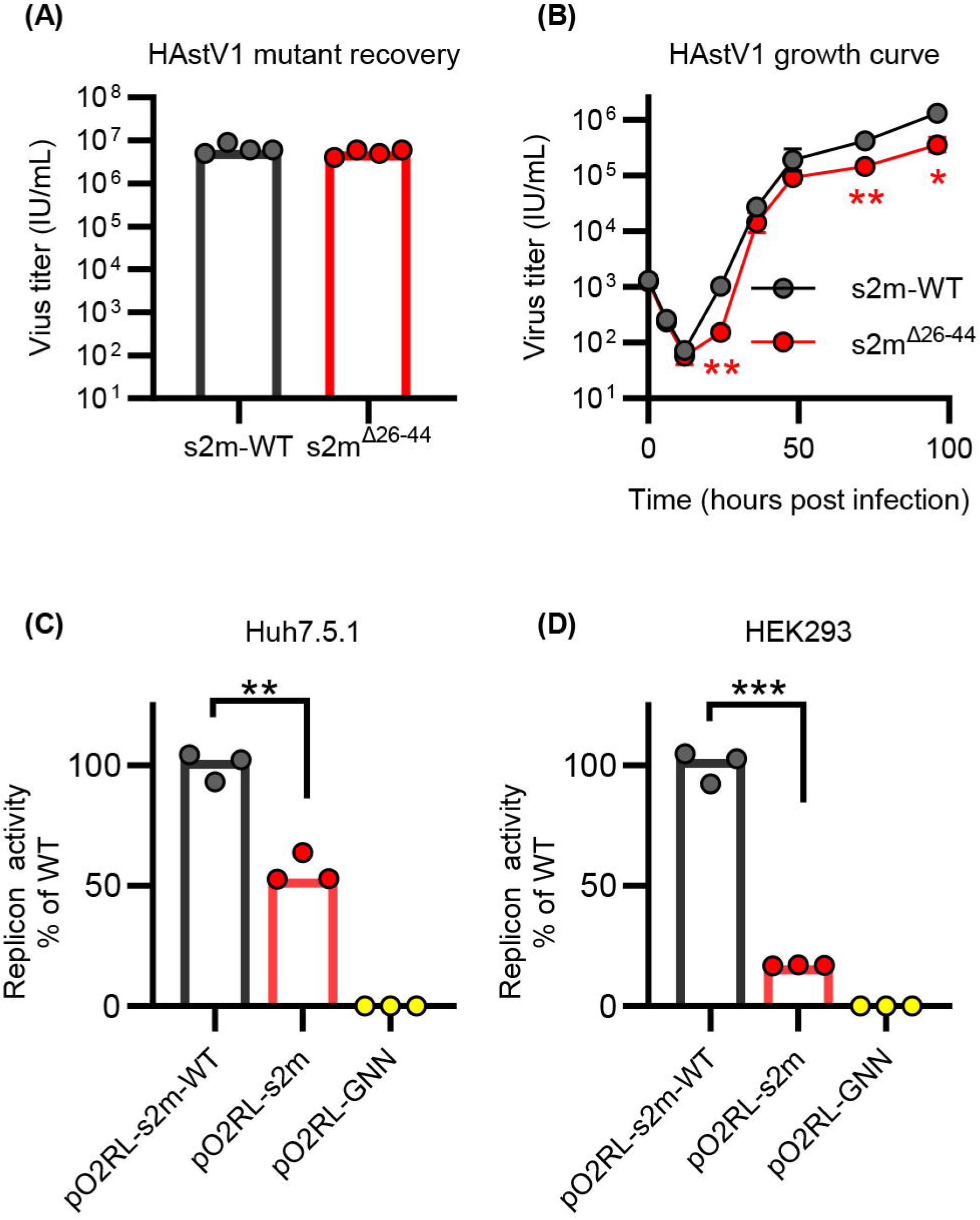
The s2m is important for human astrovirus 1. (**A**) HAstV1 genomes containing s2m-WT or a deletion of the s2m were created in quadruplicate, passaged, and viral titers were measured. (**B**) A multi-step HAstV1 growth curve was obtained by infecting Caco-2 cells with HAstV1 and HAstV1-s2m^Δ26-44^ at an MOI of 0.1. A total of three experiments were conducted. Plotted are the geometric mean virus titers with geometric standard deviations (IU/mL). A two-way ANOVA with post hoc testing by Sidak’s multiple comparison test identified reduced viral titers for HAstV1-s2m^Δ26-44^ compared to WT. (**C-D**) Median relative replicon luciferase activities measured after RNA transfection of (**C**) Huh7.5.1 and (**D**) HEK293T cells. Values are normalized so that the median HAstV1 replicon WT (pO2RL-s2m-WT) value is 100%, GNN mutant is RdRp knockout replicon and controls for background activity of the assay. A total of three experiments were conducted. WT and deletion replicons compared using a two-tailed T-test. For all graphs, * denotes P ≤ 0.05, ** denotes P ≤ 0.01. *** denotes P ≤ 0.001.

### Analysis of the four structures with mSCI <0.9 across astroviruses

Motifs at positions 23, 687, and 4538 demonstrated conservation at the VA-clade level but not across other astrovirus species as they had mSCI scores of 0 when mamastroviruses with and without avastroviruses were included and had RNAz probability scores <0.2 (**Supplemental Fig. 5, Table 1**, **Table 2**). The 4161 motif encompasses the end of ORF1b, the subgenomic promoter element, and the start codon to ORF2 (64). This element is predicted to form four intermediate stem-loop structures that we named 4161-α, −β, −γ, and −δ (**Fig. 2C**). The 4161 motif had an mSCI score of 0.21 with a RNAz probability score of 0.99. Both the RNAalifold and RNAz analyses generated a consensus structure that predicted conservation localized to the 4161β and 4161γ stem-loops, suggesting potential hot-spots of structural conservation. Therefore, we analyzed the four substructures for structural conservation (**Table 3**).

**Table 3:** Conservation scores of motif 4161 substructures.

| **Category** | **4161α** | **4161β** | **4161γ** | **4161δ** |
|---|---|---|---|---|
| mSCI score using mamastroviruses and avastroviruses (AMFE in kcal/mol) | 0 | 0.66 (-16.5) | 0.86 (-6.3) | 0 |
| mSCI score using mamastroviruses (AMFE in kcal/mol) | 0 | 1.06 (-27.5) | 1.1 (-14.4) | 0 |
| RNAz RNA-class probability score | 0 | 0.91 | 0 | 0 |

For the 4161α and 4161δ motifs, we found no conservation across all astroviruses as the mSCI and RNAz scores were 0 (**Table 3**). In contrast, we found conservation for the 4148β and 4161γ motifs as both had mSCI scores <0.9 when using all astrovirus genomes but increased to >0.9 when avastroviruses were omitted (**Fig. 7A** and **Table 3**). For the 4148β motif, RNAz also predicted conservation of structure with a score of 0.91 (**Table 3**). Inspection of the individual 4148β sequences revealed a 34-52 nucleotide long stem-loop structure with minimum free energies ranging from −10.4 to −29 kcal/mol (**Fig. 7A**). The 4161γ stem-loop contains the subgenomic promoter sequence that has high nucleotide similarity across astroviruses (**Fig. 7B**) (64). RNAz, however, did not predict structural conservation for 4161γ with a score of 0 (**Table 3**). In the mSCI metric, the contribution of the covariance value significantly outweighed the contribution of the structural predicted MFE by 2.5-fold. The combination of high nucleotide similarity, large contribution of the covariance term, and weak predicted structural AMFE (>-15 kcal/mol) can be poorly predictive of an RNA structure (38, 51, 57, 59, 61). Individual analyses of sequences revealed variability in the predicted structure, including within the VA-clade (**Fig. 7B**).

**Figure 7:**
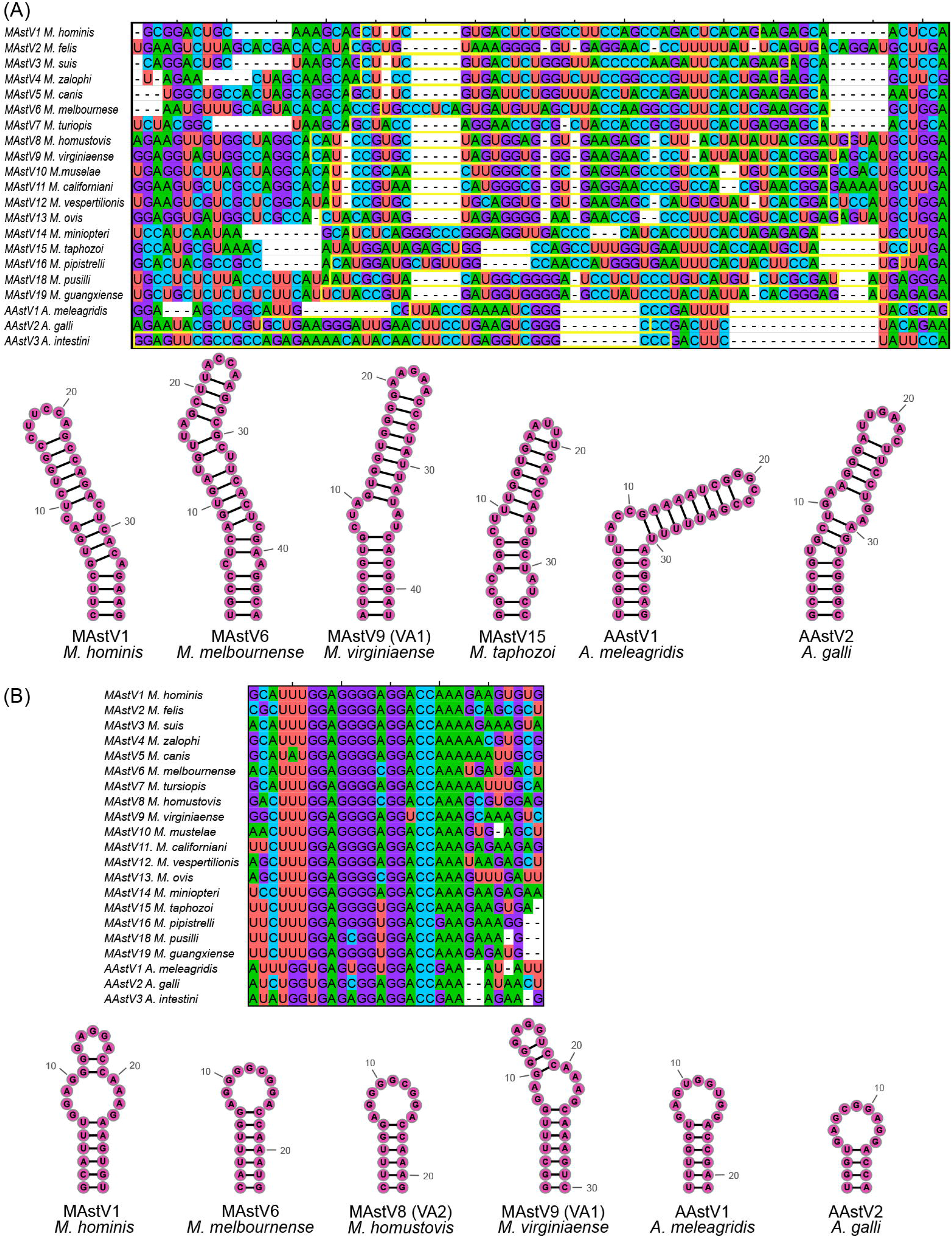
**Conservation of substructures within motif 4161**. Motif 4161 is 244 nucleotides in length (see Figure 2C) and had conservation across VA-clade astroviruses. We analyzed four substructures (4161α, 4161β, 4161γ, and 4161δ) within this motif and identified the 4161β, 4161γ motifs to have evidence of conservation across the astrovirus family. For 4161β, 4161γ, a multiple sequence alignment based on structure was generated by LocARNA, using astrovirus species recognized by ICTV and containing sequences in the region of interest. Representative predicted structures from RNA-fold are shown for each motif. Nucleotide positions are numbered relative to each individual structure. (**A**) The 4161β motif has conservation across mamastroviruses and is located near the end of ORF1b. Avastroviruses also formed a stem-loop structure in this region. Yellow rectangles denote sequences that are predicted to form a stem-loop structure. (**B**) The 4161γ substructure is located in a region that contains the subgenomic promoter sequence that has high nucleotide similarity between astroviruses. The predicted structures between astrovirus species were variable, including in size.

## Discussion

We performed SHAPE-MaP analysis and generated the first genome-wide RNA structurome of any astrovirus. Previous descriptions of astrovirus RNA motifs focused on select regions of the genome and utilized traditional *in silico* approaches (18, 20, 21, 64, 65). SHAPE-MaP combines *in virio* chemical probing with *in silico* folding data, enhancing identification of *bona fide* RNA structures(4). Using this data, we further quantified the significance of these structures by measuring their conservation across other VA1 genomes, VA-clade astroviruses, and at the family level. This data sets the foundation to study these RNA structures and their role in the lifecycle of VA1 and other astroviruses.

Our analysis identified both previously known and novel structures of interest. The RFE-SL served as a positive control for our analyses as it has been previously identified to be functionally conserved and had an mSCI >0.9 across the astrovirus family(17–19). Interestingly, the RFE-SL had different structural conformations, suggesting that ribosomal stalling is not restricted to a single conformation. Our analysis identified 30 structures with an mSCI of >0.9 in VA1 genomes, and when we examined the VA-clade of astroviruses, six structures had an mSCI of >0.9 and AMFE <-15 kcal/mol. This list includes motif 4161 that is encoded at the end of ORF1b and the start of ORF2 and may have important function(s) in the astrovirus lifecycle, possibly contributing to the steps of translation termination of ORF1b, initiation of translation of ORF2, or production of subgenomic RNA strands(5). We identified four substructures within 4161, including 4161β that had structural conservation amongst mammal-infecting astroviruses. In contrast, the 4161γ motif had high sequence similarity but had mixed results regarding structural conservation (**Fig. 7B**). Mutagenesis of nucleotides contained within 4161γ was recently performed in HAstV1 and astrovirus MLB2 using replicon systems, resulting in reduced replication(15). It is unclear if this effect is due to alteration of the nucleotide sequence or structure and further testing is needed.

The s2m sequence and structure are conserved in most astroviruses and in viruses of other families (24). Despite the first identification of the s2m in astroviruses over 30 years ago, the study of the s2m has been mostly done in the context of coronaviruses(20, 21, 23–26, 28, 50, 66). We performed mutagenesis studies on this element and found that the s2m structure was essential for the VA1 lifecycle. G-C base pairs are rigorously conserved across s2m sequences, with significant covariation occurring at the base of the s2m (nucleotides 1-6 and 39-44; **Fig. 4A** and **4B**), further supporting the importance of the structure. We also found that VA1 tolerates disruption of the stop codon and the addition of 16 amino acids to the C-terminus of ORF2, as long as the s2m predicted structure was maintained (s2m^18,25^ and s2m^12,18,25,34^). ORF2 encodes the capsid protein that undergoes proteolytic cleavage(67–71). It is possible that VA1 tolerates additional amino acids because this peptide is not included in the mature capsid protein in the context of the virion.

We also determined that not all nucleotide positions of the s2m are essential, as we showed positions not predicted to form G-C base pairs can be substituted and still produce viral progeny (s2m^9^; **Fig. 4C-E**). In the crystal structure for the SARS-CoV-1 s2m, position 9 was hypothesized to form a tertiary interaction with nucleotide 31 and may also bind a magnesium ion, suggesting this position may contribute to the s2m structure(26). Our results suggest that this position could have modest, but non-essential contributions for the s2m, and further testing will characterize the effects of nucleotide diversity in this position.

We also tested a unique genetic variant that is only present in the SARS-CoV-2 s2m (uracil) by substituting the guanine of the VA1 s2m with an uracil at position 33 (**Fig. 4A**). This variant occurs at a G-C binding pair and results in a disrupted s2m secondary structure. This VA1 s2m mutant (s2m^33^) was not viable, demonstrating that there are fundamental differences between the VA1 and SARS-CoV-2 s2m during the viral lifecycle (**Fig. 4C**). Virus-specific differences are also present within the astrovirus family as not all astroviruses contain an s2m in their genome, indicating that the s2m is not an essential element across the entire family. We tested the significance of the s2m for a different astrovirus, HAstV1, and found that the HAstV1 s2m was important but not essential for replication *in vitro* (**Fig. 6**). The virus-specific effect of the s2m in astroviruses is consistent with the results from studies of the s2m in coronaviruses to date, as loss of the s2m resulted in one log decrease in IBV infectious titers, while the s2m was dispensable for SARS-CoV-2(27, 28). These findings emphasize that despite the high conservation of the s2m in sequence and structure across different viral families, the importance of the s2m’s function in the viral lifecycle has evolutionarily diverged. HAstV1 and IBV may have redundant mechanisms that can partially compensate for loss of the s2m. Because the SARS-CoV-2 s2m is completely dispensable, there are likely other genomic features that can compensate for loss of function. Thus, the SARS-CoV-2 s2m can tolerate accumulation of mutations that may alter the s2m structure and render the s2m non-functional, as demonstrated by the inability of the VA1 s2m to tolerate the unique uracil genetic variant present in the SARS-CoV-2 s2m(27). In the more recent SARS-CoV-2 variants of concern, the s2m has been partially deleted, further highlighting the unique evolutionary path for the s2m in this virus(27).

Critical to studying the evolution of the s2m’s importance in viral genomes is understanding its underlying function(s). Various hypotheses have been proposed, including roles in translation, viral genome stability or spacing, and formation of RNA-RNA kissing complexes(25, 26, 28, 72–74). Our results suggest a role for capsid production, potentially at the steps of RNA replication or translation. In the future, we can dissect the mechanisms behind the essential nature of the VA1 s2m. The s2m is present in viruses of at least five divergent viral families and these viruses can infect diverse organisms including mammals, birds, and arthropods. If the s2m has a common pro-viral mechanism, it is possible that s2m-containing viruses subvert a pathway that is evolutionary conserved across these hosts. In future work, we will determine if the s2m has a function that is central to all of these viruses and elucidate the mechanisms that explain why the s2m is essential, important, or dispensable for each virus.

In summary, we have characterized the structurome for VA1 and identified RNA motifs of interest that are conserved in other VA1 genomes, VA-clade astroviruses, and across the family. We tested the most conserved structure, the s2m, and found it was essential for the lifecycle of VA1 and expression of viral capsid. We have set the foundation to dissect the function of the s2m and to better understand its evolutionary history. Additional study of the s2m will provide mechanistic insights into viral biology of highly divergent viral families.

## Acknowledgements

none

## Author Contributions Statement

M.C.O: Conceptualization, data curation, formal analysis, investigation, methodology, writing original draft. L.H.: Conceptualization, data curation, formal analysis, investigation, methodology, validation, writing original draft. V.L.: Conceptualization, data curation, formal analysis, funding acquisition investigation, methodology, writing review and editing. A.J: Data curation, formal analysis, investigation, methodology. A.H.: Data curation, formal analysis, investigation. D.W.: Conceptualization, funding acquisition, supervision, writing. A.C.M.B.: Conceptualization, funding acquisition, investigation, methodology, project administration, supervision, writing. A.B.J.: Conceptualization, data curation, formal analysis, funding acquisition, investigation, methodology, project administration, resources, supervision, validation, visualization, writing.

---

**Supplemental Table 1:**
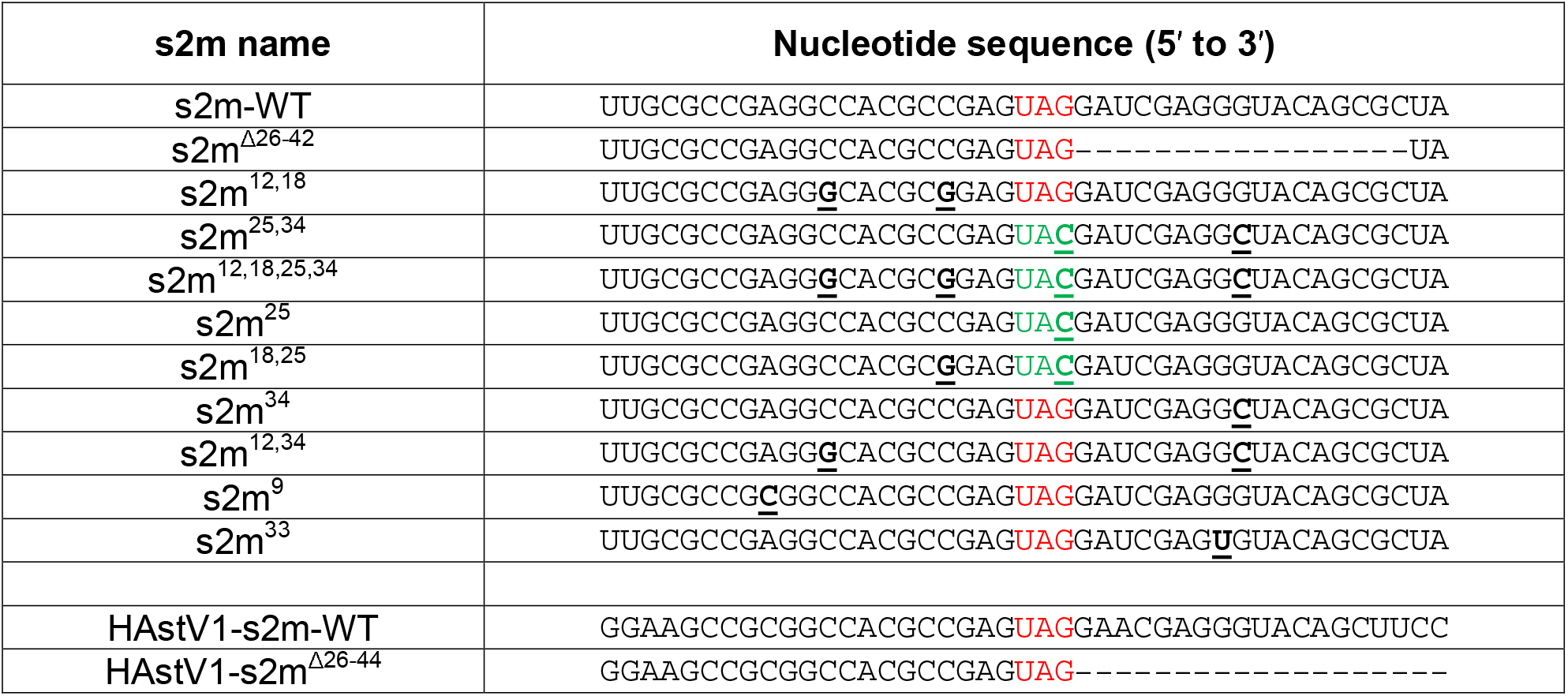
Nucleotide sequences of the different s2m sequences used in this study. Mutations relative to the wild-type virus s2m are highlighted in bold and underlined. Deleted nucleotides are represented by a dash. Predicted stop codon for ORF2 for astroviruses highlighted in red, mutated stop codon sequence highlighted in green.

**Supplemental Table 2:** Amino acid sequences of VA1 wild-type and s2m mutant viruses. Depicted are the C-terminal amino acid sequences for VA1 ORF2 of the recombinant viruses. In s2m-WT and most other s2m mutant viruses, the predicted ORF2 gene contains a stop codon after the glutamic acid (E) residue. Mutants s2m^25^, s2m^18,25^, s2m^25,34^, and s2m^12,18,25,34^ contain a mutation (position 25 of the s2m) that disrupts the stop codon resulting in addition of 16 amino acids to C-terminal end of ORF2 (bold).

| **s2m name** | **Amino acid sequence of the C-terminus of VA1 ORF2** |
|---|---|
| s2m-WT | HVSDGAAIAVKKKLRRGHAE---------------- |
| s2m<sup>Δ26-42</sup> | HVSDGAAIAVKKKLRRGHAE---------------- |
| s2m<sup>12,18</sup> | HVSDGAAIAVKKKLRRGHAE---------------- |
| s2m<sup>25,34</sup> | HVSDGAAIAVKKKLRRGHAE**YDRGYSAKLITRGVNQ** |
| s2m<sup>12,18,25,34</sup> | HVSDGAAIAVKKKLRRGHAE**YDRGYSAKLITRGVNQ** |
| s2m<sup>25</sup> | HVSDGAAIAVKKKLRRGHAE**YDRGYSAKLITRGVNQ** |
| s2m<sup>18,25</sup> | HVSDGAAIAVKKKLRRGHAE**YDRGYSAKLITRGVNQ** |
| s2m<sup>34</sup> | HVSDGAAIAVKKKLRRGHAE---------------- |
| s2m<sup>12,34</sup> | HVSDGAAIAVKKKLRRGHAE---------------- |
| s2m<sup>9</sup> | HVSDGAAIAVKKKLRRGHAE---------------- |
| s2m<sup>33</sup> | HVSDGAAIAVKKKLRRGHAE---------------- |

**Supplemental Table 3:**
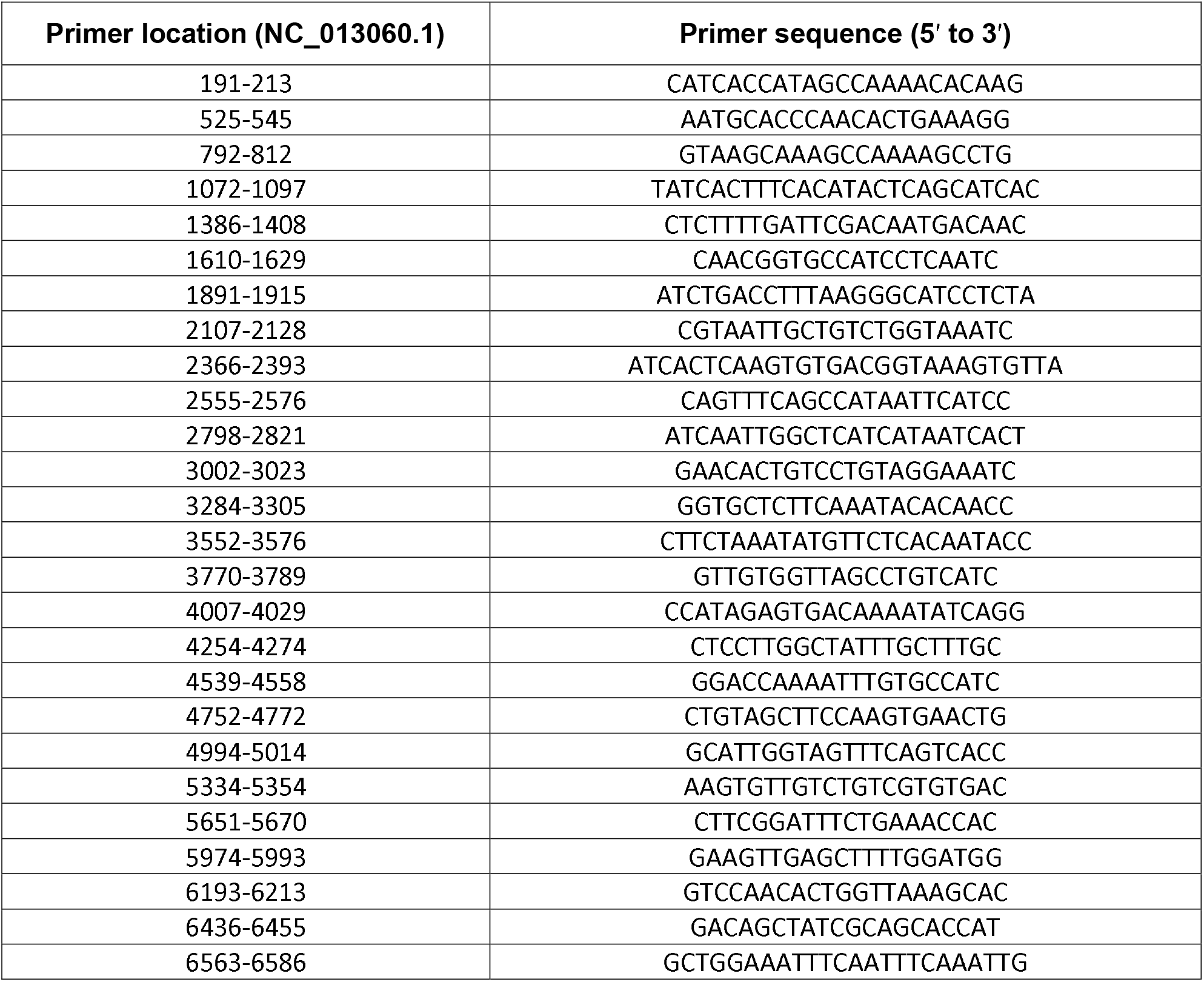
Primer sequences used for sequencing the VA1 genome for SHAPE-MaP. Location of primers based on reference VA1 genome NC_013060.1.

**Supplemental Table 4:** Astrovirus genomes used to identify structures across the VA-clade and astrovirus family. For the astrovirus family, the recognized ICTV genomes were used for study.

| **Genome** | **Genbank Accession Number** |
|---|---|
| *Mamastrovirus hominis/*MAstV1 | Z25771.1 |
| *Mamastrovirus felis/*MAstV2 | KM017741 |
| *Mamastrovirus suis/*MAstV3 | KF787112 |
| *Mamastrovirus zalophi/*MAstV4 | FJ890352 |
| *Mamastrovirus canis/*MAstV5 | FM213330 |
| *Mamastrovirus melbournense/*MAstV6 | FJ222451 |
| *Mamastrovirus tursiopis/*MAstV7 | FJ890355 |
| *Mamastrovirus homustovis*/VA2/MAstV8 | GQ415660 |
| *Mamastrovirus virginiaense/*VA1/MAstV9 | FJ973620 |
| VA3 | NC_019026.1 |
| VA4 | NC_019027.1 |
| BF34/VA5 | NC_024472.1 |
| *Mamastrovirus mustelae/*MAstV10 | AY179509 |
| *Mamastrovirus californiani/*MAstV11 | FJ890351 |
| *Mamastrovirus vespertilionis/*MAstV12 | FJ571067 |
| *Mamastrovirus ovis/*MAstV13 | Y15937 |
| *Mamastrovirus miniopteri/*MAstV14 | EU847144 |
| *Mamastrovirus taphozoi/*MAstV15 | FJ571066 |
| *Mamastrovirus pipistrelle/*MAstV16 | EU847145 |
| *Mamastrovirus hipposideri/*MAstV17 | FJ571074 |
| *Mamastrovirus pusilli/*MAstV18 | EU847155 |
| *Mamastrovirus guangxiense/*MAstV19 | FJ571065 |
| *Avastrovirus meleagridis/*AAstV1 | Y15936 |
| *Avastrovirus galli/*AAstV2 | AB033998 |
| *Avastrovirus intestini/*AAstV3 | AF206663 |

**Supplemental Figure 1:**
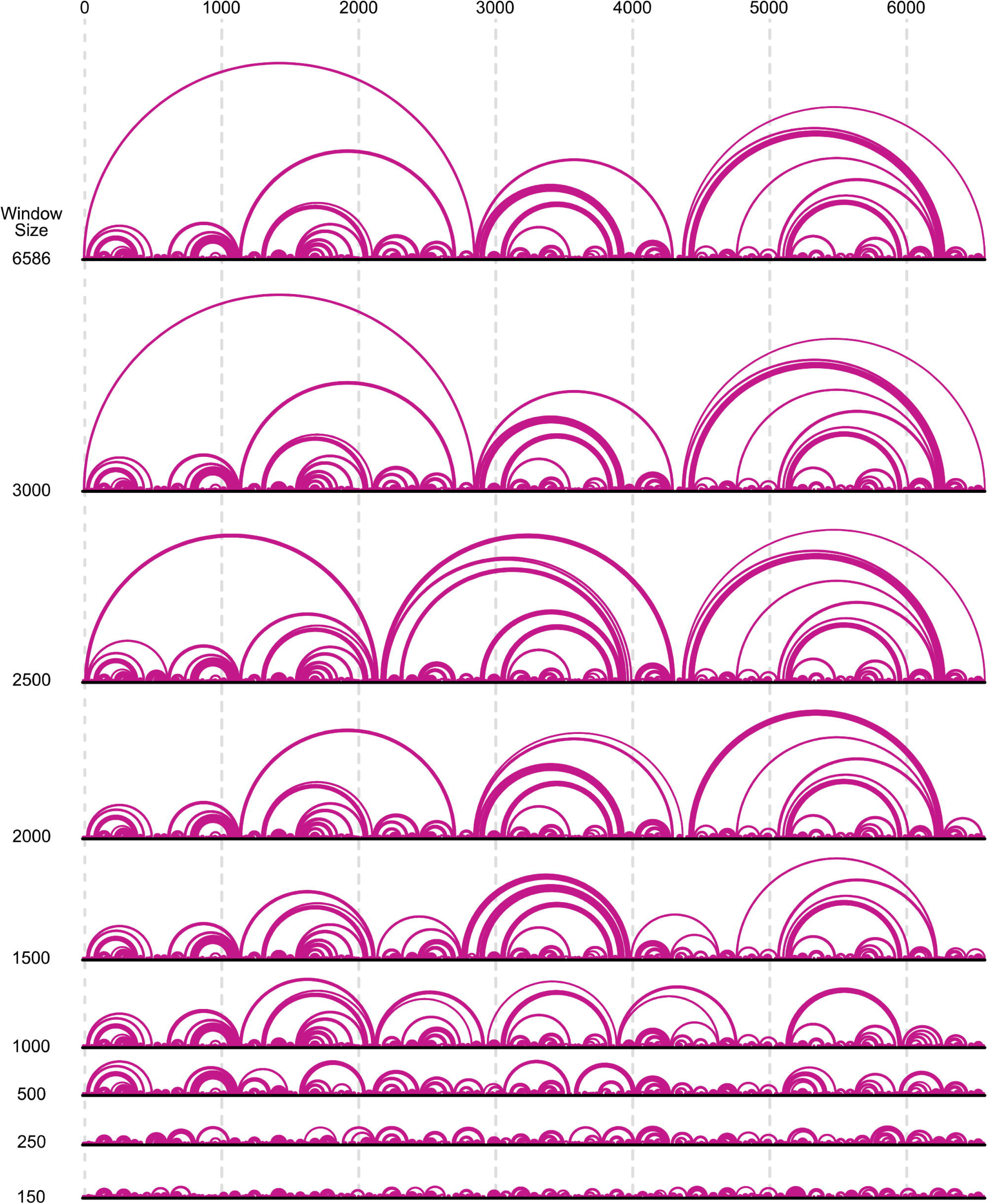
Arc diagrams of the RNA structures detected in the VA1 genome. SHAPE-MaP reactivity data was used to identify base-pairing, using different window sizes: 150, 250, 500, 1000, 1500, 2000, 2500, 3000, and 6586 nucleotide maximum interaction distances.

**Supplemental Figure 2:**
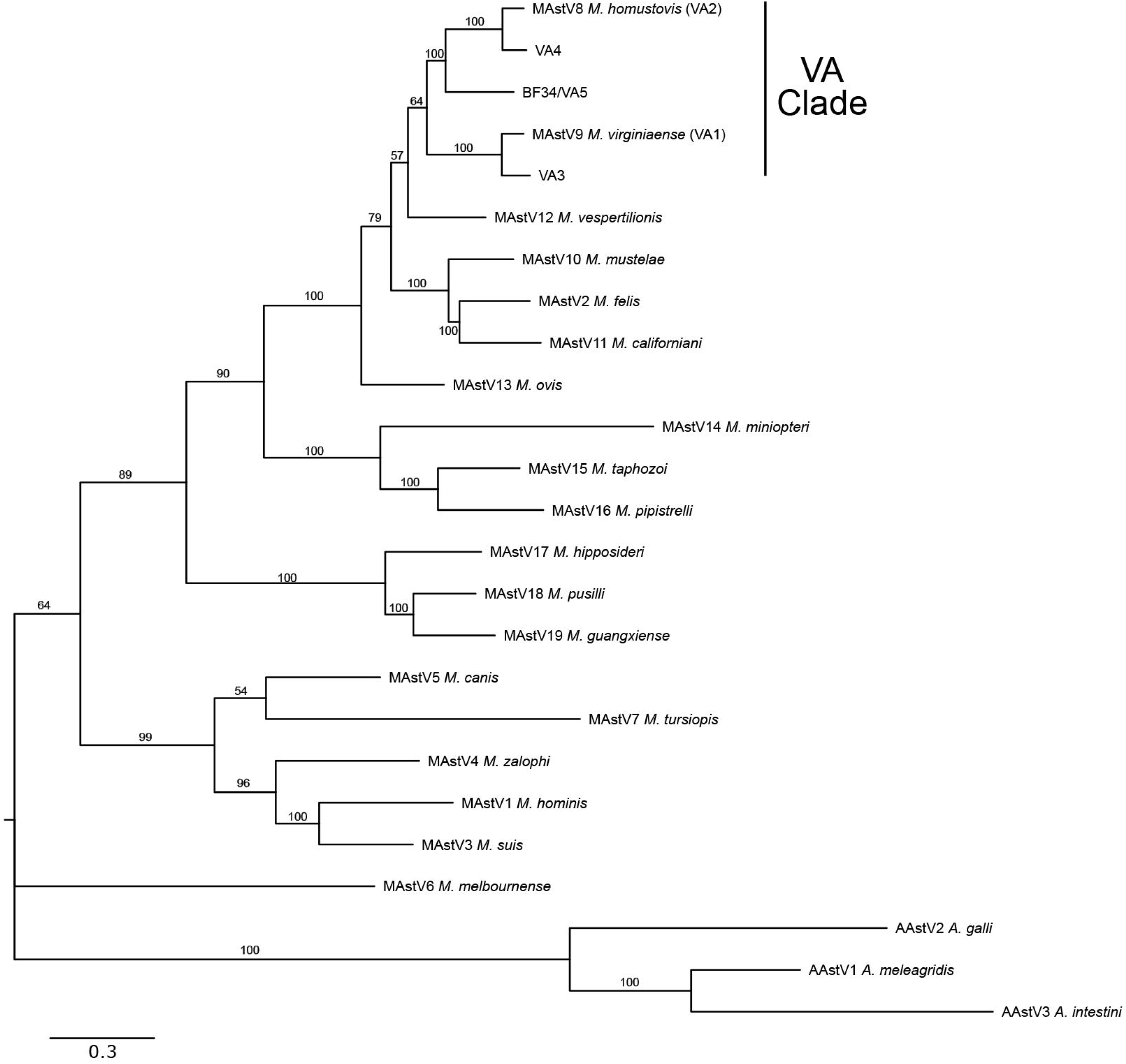
Phylogenetic tree of ORF2 of ICTV recognized astrovirus species with VA-clade astroviruses. A total of 22 astrovirus species plus 3 additional members of the VA-clade were included for analysis. The amino acid sequences for ORF2 were aligned using CLUSTALW and noninformative regions removed by trimAI. A maximum likelihood tree was generated using the LG models with discrete gamma distribution in MEGA12, with 100 bootstraps.

**Supplemental Figure 3:**
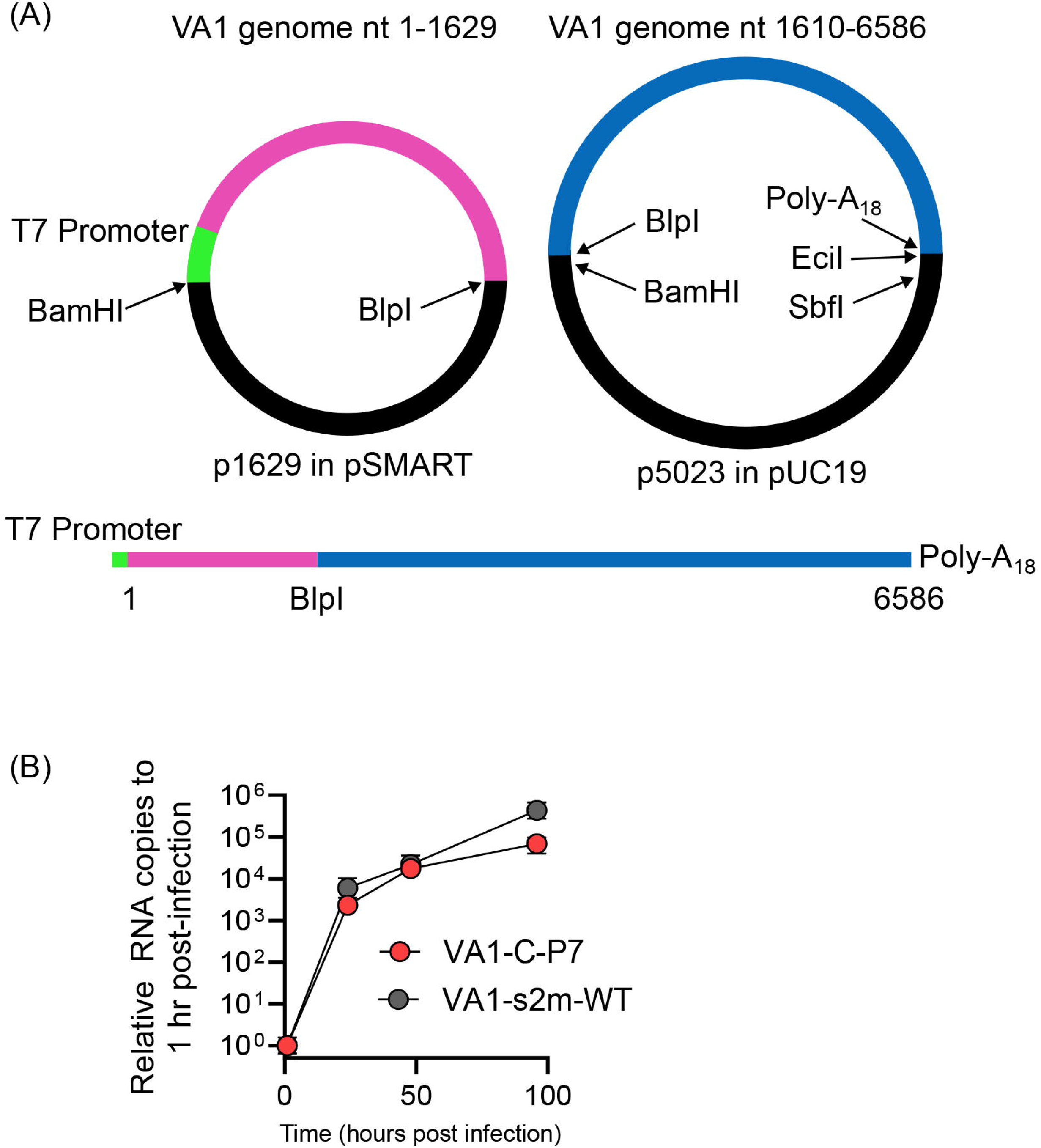
Design of the Astrovirus VA1 reverse genetics system. (A) Schematic of the Astrovirus VA1 reverse genetics system with the genome split into two plasmids. The p1629 plasmid contains the T7 promoter followed by nucleotides 1-1629. The p5023 plasmid contains nucleotides 1610-6586, followed by a Poly-A tail of 18 adenosines. Restriction digest sites are noted. Once combined through Gibson Assembly, the full VA1 genome can be used as a template for *in vitro* transcription. (B) Multi-step growth curve with VA1 comparing an isolate that has been previously propagated in Caco-2 cells for seven passages (VA1-C-P7) and contains 5 mutations relative to the reference VA1 genome (NC_013060.1). VA1-s2m-WT is a recombinant virus generated from the VA1 reverse genetics system. RNA was measured 0-, 24-, 48-, and 96 hours post-infection. Geometric means are shown with error bars represent geometric standard deviation.

**Supplemental Figure 4:**
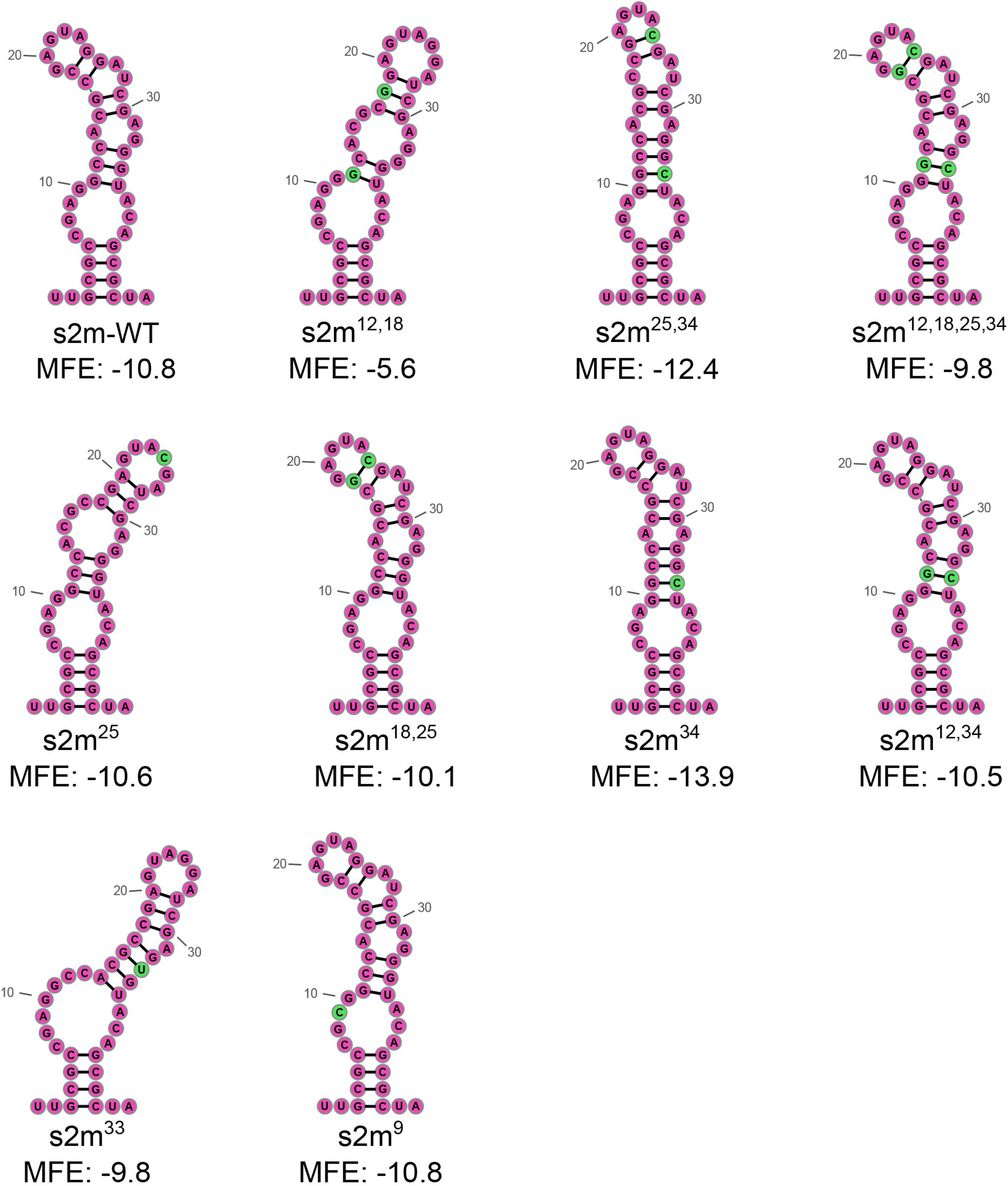
Predicted VA1 WT and mutant s2m secondary structures. The WT and mutant s2m RNA sequences substituted into the VA1 genome were analyzed using RNAfold. The predicted minimum free energy secondary structure is depicted including calculated the minimum free energy (MFE). Nucleotide position 23 from the multiple-sequence alignment from Fig. 4A is not included in the numbering of the s2m structures since it was an insertion exclusive to *M. mustelae*

**Supplemental Figure 5:**
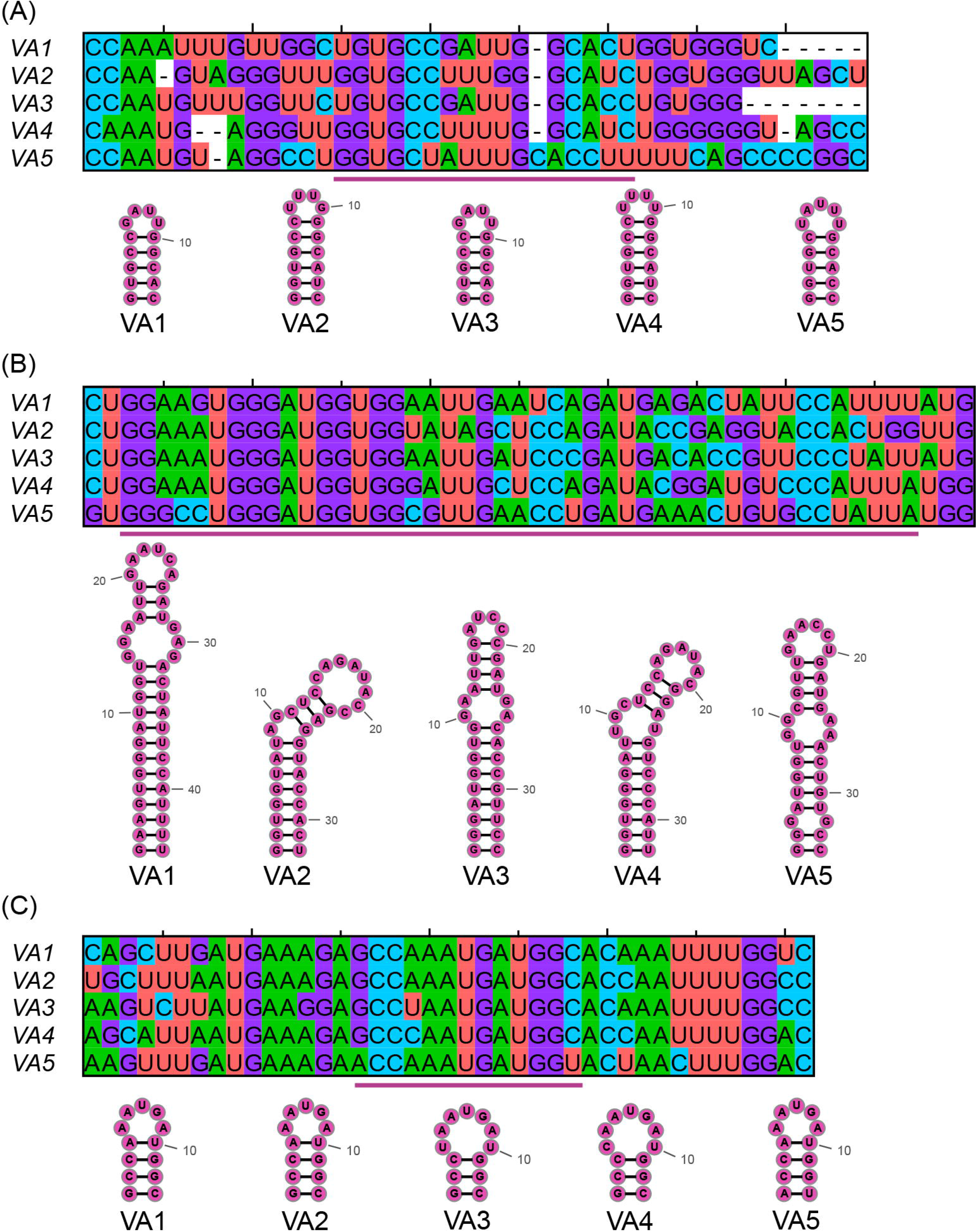
Three structures conserved in VA-clade astroviruses. Multiple sequence alignments by CLUSTALW and representative structures for each motif are depicted. The fuchsia bar represents the location of the RNA elements in the multiple sequence alignment. For each structure, the nucleotide positions are numbered relative to each individual structure. (A) Stem-loop structure in the 5′ UTR of VA-clade astroviruses, centered at nucleotide 23. (B) Motif centered at nucleotide position 687. Variability in the length and structure of the motif was noted across VA astroviruses, ranging from 32-44 nucleotides. (C) Motif 4538 is a small stem-loop located in ORF2.

## References

1. Belshaw, R., Pybus, O.G. and Rambaut, A. (2007) The evolution of genome compression and genomic novelty in RNA viruses. Genome Res., 17, 1496–504.

2. Jaafar, Z.A. and Kieft, J.S. (2019) Viral RNA structure-based strategies to manipulate translation. Nat. Rev. Microbiol., 17, 110–123.

3. Smyth, R.P., Negroni, M., Lever, A.M., et al. (2018) RNA Structure-A Neglected Puppet Master for the Evolution of Virus and Host Immunity. Front. Immunol., 9, 2097.

4. Boerneke, M.A., Ehrhardt, J.E. and Weeks, K.M. (2019) Physical and Functional Analysis of Viral RNA Genomes by SHAPE. Annu. Rev. Virol., 6, 93–117.

5. Bosch, A., Pintó, R.M. and Guix, S. (2014) Human astroviruses. Clin. Microbiol. Rev., 27, 1048–74.

6. Janowski, A.B. (2021) Beyond the Gastrointestinal Tract: The Emerging and Diverse Tissue Tropisms of Astroviruses. Viruses, 13.

7. Lentz, A., López, T., Ykema, M., et al. (2026) Human astroviruses: molecular virology. Microbiol. Mol. Biol. Rev., 10.1128/mmbr.00255-25.

8. Kuhn, J.H. (2024) Family: Astroviridae (Interim Report).

9. Owen, M.C., Zhou, Y., Dudley, H., et al. (2025) Novel murine model of human astrovirus infection reveals cardiovascular tropism. J. Virol., 99, e0024025.

10. Janowski, A.B., Owen, M.C., Dudley, H., et al. (2021) High Seropositivity Rate of Neutralizing Antibodies to Astrovirus VA1 in Human Populations. mSphere, 6, e0048421.

11. Burbelo, P.D., Ching, K.H., Esper, F., et al. (2011) Serological studies confirm the novel astrovirus HMOAstV-C as a highly prevalent human infectious agent. PLoS One, 6, e22576.

12. Phan, T.G., Nordgren, J., Ouermi, D., et al. (2014) New astrovirus in human feces from Burkina Faso. J. Clin. Virol., 60, 161–4.

13. Meyer, C.T., Bauer, I.K., Antonio, M., et al. (2015) Prevalence of classic, MLB-clade and VA-clade Astroviruses in Kenya and The Gambia. Virol. J., 12, 78.

14. Tao, Z., Lin, X., Liu, Y., et al. (2022) Detection of multiple human astroviruses in sewage by next generation sequencing. Water Res., 218, 118523.

15. Noyvert, D., Darr, I.M., Fominykh, K., et al. (2026) The dynamics and strategy of RNA replication in astroviruses. NAR molecular medicine, 3, ugag021.

16. Lulla, V. and Firth, A.E. (2020) A hidden gene in astroviruses encodes a viroporin. Nat. Commun., 11, 4070.

17. Marczinke, B., Bloys, A.J., Brown, T.D., et al. (1994) The human astrovirus RNA-dependent RNA polymerase coding region is expressed by ribosomal frameshifting. J. Virol., 68, 5588–95.

18. Jiang, B., Monroe, S.S., Koonin, E. V, et al. (1993) RNA sequence of astrovirus: distinctive genomic organization and a putative retrovirus-like ribosomal frameshifting signal that directs the viral replicase synthesis. Proc. Natl. Acad. Sci. U. S. A., 90, 10539–43.

19. Lewis, T.L. and Matsui, S.M. (1997) Studies of the astrovirus signal that induces (−1) ribosomal frameshifting. Adv. Exp. Med. Biol., 412, 323–30.

20. Monroe, S.S., Jiang, B., Stine, S.E., et al. (1993) Subgenomic RNA sequence of human astrovirus supports classification of Astroviridae as a new family of RNA viruses. J. Virol., 67, 3611–4.

21. Monceyron, C., Grinde, B. and Jonassen, T.O. (1997) Molecular characterisation of the 3’-end of the astrovirus genome. Arch. Virol., 142, 699–706.

22. Jonassen, C.M., Jonassen, T.O. and Grinde, B. (1998) A common RNA motif in the 3’ end of the genomes of astroviruses, avian infectious bronchitis virus and an equine rhinovirus. J. Gen. Virol., 79 (Pt 4), 715–8.

23. Tengs, T. and Jonassen, C.M. (2016) Distribution and Evolutionary History of the Mobile Genetic Element s2m in Coronaviruses. Diseases, 4.

24. Tengs, T., Delwiche, C.F. and Monceyron Jonassen, C. (2021) A genetic element in the SARS-CoV-2 genome is shared with multiple insect species. J. Gen. Virol., 102.

25. Tengs, T., Kristoffersen, A.B., Bachvaroff, T.R., et al. (2013) A mobile genetic element with unknown function found in distantly related viruses. Virol. J., 10, 132.

26. Robertson, M.P., Igel, H., Baertsch, R., et al. (2005) The structure of a rigorously conserved RNA element within the SARS virus genome. PLoS Biol., 3, e5.

27. Jiang, H., Joshi, A., Gan, T., et al. (2023) The Highly Conserved Stem-Loop II Motif Is Dispensable for SARS-CoV-2. J. Virol., 97, e0063523.

28. Keep, S., Dowgier, G., Lulla, V., et al. (2023) Deletion of the s2m RNA Structure in the Avian Coronavirus Infectious Bronchitis Virus and Human Astrovirus Results in Sequence Insertions. J. Virol., 97, e0003823.

29. Janowski, A.B., Klein, R.S. and Wang, D. (2019) Differential In Vitro Infection of Neural Cells by Astroviruses. mBio, 10.

30. Joshi, A., Huang, L.-C. and Boon, A.C.M. (2026) In virio secondary RNA structure analysis of influenza A virus. 10.64898/2026.02.09.704913.

31. Busan, S. and Weeks, K.M. (2018) Accurate detection of chemical modifications in RNA by mutational profiling (MaP) with ShapeMapper 2. RNA, 24, 143–148.

32. Reuter, J.S. and Mathews, D.H. (2010) RNAstructure: software for RNA secondary structure prediction and analysis. BMC Bioinformatics, 11, 129.

33. Alzohairy, A. (2011) BioEdit: An important software for molecular biology. GERF Bulletin of Biosciences, 2.

34. Lorenz, R., Bernhart, S.H., Höner Zu Siederdissen, C., et al. (2011) ViennaRNA Package 2.0. Algorithms Mol. Biol., 6, 26.

35. Johnson, P.Z. and Simon, A.E. (2023) RNAcanvas: interactive drawing and exploration of nucleic acid structures. Nucleic Acids Res., 51, W501–W508.

36. Kumar, S., Stecher, G., Suleski, M., et al. (2024) MEGA12: Molecular Evolutionary Genetic Analysis Version 12 for Adaptive and Green Computing. Mol. Biol. Evol., 41.

37. Gruber, A.R., Bernhart, S.H., Hofacker, I.L., et al. (2008) Strategies for measuring evolutionary conservation of RNA secondary structures. BMC Bioinformatics, 9, 122.

38. Bernhart, S.H., Hofacker, I.L., Will, S., et al. (2008) RNAalifold: improved consensus structure prediction for RNA alignments. BMC Bioinformatics, 9, 474.

39. Lindgreen, S., Gardner, P.P. and Krogh, A. (2006) Measuring covariation in RNA alignments: physical realism improves information measures. Bioinformatics, 22, 2988–95.

40. Will, S., Joshi, T., Hofacker, I.L., et al. (2012) LocARNA-P: accurate boundary prediction and improved detection of structural RNAs. RNA, 18, 900–14.

41. Gruber, A.R., Findeiß, S., Washietl, S., et al. (2010) RNAz 2.0: improved noncoding RNA detection. Pac. Symp. Biocomput.

42. Capella-Gutiérrez, S., Silla-Martínez, J.M. and Gabaldón, T. (2009) trimAl: a tool for automated alignment trimming in large-scale phylogenetic analyses. Bioinformatics, 25, 1972–3.

43. Geigenmüller, U., Ginzton, N.H. and Matsui, S.M. (1997) Construction of a genome-length cDNA clone for human astrovirus serotype 1 and synthesis of infectious RNA transcripts. J. Virol., 71, 1713–7.

44. Finkbeiner, S.R., Li, Y., Ruone, S., et al. (2009) Identification of a novel astrovirus (astrovirus VA1) associated with an outbreak of acute gastroenteritis. J. Virol., 83, 10836–9.

45. Janowski, A.B., Bauer, I.K., Holtz, L.R., et al. (2017) Propagation of Astrovirus VA1, a Neurotropic Human Astrovirus, in Cell Culture. J. Virol., 91.

46. Janowski, A.B. and Wang, D. (2019) Infection and Propagation of Astrovirus VA1 in Cell Culture. Curr. Protoc. Microbiol., 52, e73.

47. Janowski, A.B., Owen, M.C., Dudley, H., et al. (2021) High Seropositivity Rate of Neutralizing Antibodies to Astrovirus VA1 in Human Populations. mSphere, 6, e0048421.

48. Ramírez-Bello, I., López, T., Espinosa, R., et al. (2024) Mouse and human immune responses share neutralization epitopes of HAstV-VA1. J. Virol., 98, e0097124.

49. Ali, H., Noyvert, D., Hankinson, J., et al. (2024) The astrovirus N-terminal nonstructural protein anchors replication complexes to the perinuclear ER membranes. PLoS Pathog., 20, e1011959.

50. Lulla, V., Wandel, M.P., Bandyra, K.J., et al. (2021) Targeting the Conserved Stem Loop 2 Motif in the SARS-CoV-2 Genome. J. Virol., 95, e0066321.

51. Gao, W., Yang, A. and Rivas, E. (2023) Thirteen dubious ways to detect conserved structural RNAs. IUBMB Life, 75, 471–492.

52. Kiening, M., Weber, F. and Frishman, D. (2017) Conserved RNA structures in the intergenic regions of ambisense viruses. Sci. Rep., 7, 16625.

53. Kiening, M., Ochsenreiter, R., Hellinger, H.-J., et al. (2019) Conserved Secondary Structures in Viral mRNAs. Viruses, 11.

54. Patiño-Galindo, J.Á., González-Candelas, F. and Pybus, O.G. (2018) The Effect of RNA Substitution Models on Viroid and RNA Virus Phylogenies. Genome Biol. Evol., 10, 657–666.

55. Moss, W.N., Priore, S.F. and Turner, D.H. (2011) Identification of potential conserved RNA secondary structure throughout influenza A coding regions. RNA, 17, 991–1011.

56. Gardner, P.P., Wilm, A. and Washietl, S. (2005) A benchmark of multiple sequence alignment programs upon structural RNAs. Nucleic Acids Res., 33, 2433–9.

57. Zhang, B.H., Pan, X.P., Cox, S.B., et al. (2006) Evidence that miRNAs are different from other RNAs. Cell. Mol. Life Sci., 63, 246–54.

58. Sankar, S., Borkakoti, J., Ramamurthy, M., et al. (2018) Identification of tell-tale patterns in the 3’ non-coding region of hantaviruses that distinguish HCPS-causing hantaviruses from HFRS-causing hantaviruses. Emerg. Microbes Infect., 7, 32.

59. Clote, P., Ferré, F., Kranakis, E., et al. (2005) Structural RNA has lower folding energy than random RNA of the same dinucleotide frequency. RNA, 11, 578–91.

60. Trotta, E. (2014) On the normalization of the minimum free energy of RNAs by sequence length. PLoS One, 9, e113380.

61. Rivas, E. (2021) Evolutionary conservation of RNA sequence and structure. Wiley Interdiscip. Rev. RNA, 12, e1649.

62. Rojas-Cruz, A.F., Gallego-Gómez, J.C. and Bermúdez-Santana, C.I. (2022) RNA structure-altering mutations underlying positive selection on Spike protein reveal novel putative signatures to trace crossing host-species barriers in Betacoronavirus. RNA Biol., 19, 1019–1044.

63. Rangan, R., Zheludev, I.N., Hagey, R.J., et al. (2020) RNA genome conservation and secondary structure in SARS-CoV-2 and SARS-related viruses: a first look. RNA, 26, 937–959.

64. Jonassen, C.M., Jonassen T, T.Ø., Sveen, T.M., et al. (2003) Complete genomic sequences of astroviruses from sheep and turkey: comparison with related viruses. Virus Res., 91, 195–201.

65. Schroeder, S.J. (2018) Challenges and approaches to predicting RNA with multiple functional structures. RNA, 24, 1615–1624.

66. Kofstad, T. and Jonassen, C.M. (2011) Screening of feral and wood pigeons for viruses harbouring a conserved mobile viral element: characterization of novel Astroviruses and Picornaviruses. PLoS One, 6, e25964.

67. Dryden, K.A., Tihova, M., Nowotny, N., et al. (2012) Immature and mature human astrovirus: structure, conformational changes, and similarities to hepatitis E virus. J. Mol. Biol., 422, 650–658.

68. Banos-Lara, M. del R. and Méndez, E. (2010) Role of individual caspases induced by astrovirus on the processing of its structural protein and its release from the cell through a non-lytic mechanism. Virology, 401, 322–32.

69. Méndez, E., Fernández-Luna, T., López, S., et al. (2002) Proteolytic processing of a serotype 8 human astrovirus ORF2 polyprotein. J. Virol., 76, 7996–8002.

70. Bass, D.M. and Qiu, S. (2000) Proteolytic processing of the astrovirus capsid. J. Virol., 74, 1810–4.

71. Aguilera-Flores, C., López, T., Zamudio, F., et al. (2022) The Capsid Precursor Protein of Astrovirus VA1 Is Proteolytically Processed Intracellularly. J. Virol., 96, e0066522.

72. Ziv, O., Price, J., Shalamova, L., et al. (2020) The Short- and Long-Range RNA-RNA Interactome of SARS-CoV-2. Mol. Cell, 80, 1067–1077.e5.

73. Imperatore, J.A., Cunningham, C.L., Pellegrene, K.A., et al. (2022) Highly conserved s2m element of SARS-CoV-2 dimerizes via a kissing complex and interacts with host miRNA-1307-3p. Nucleic Acids Res., 50, 1017–1032.

74. Kensinger, A.H., Makowski, J.A., Mihailescu, M.R., et al. (2025) Structural Prediction of Coronavirus s2m Kissing Complexes and Extended Duplexes. ACS physical chemistry Au, 5, 410–424.

